# Terahertz waves modulate glial responses and enhance functional recovery after traumatic brain injury in mice

**DOI:** 10.64898/2026.11.30.770104

**Authors:** Qinlong Ma, Kaijie Wu, Zhixin He, Min Lin, Jianxiong Zhang, Rui Song, Chaoyue Yang, Siman Li, Yadong Zhang, Kuan Zhang, Mindi He, Peng Gao, Ping Deng, Lei Zhang, Zhengping Yu, Huifeng Pi, Chunhai Chen

## Abstract

The development of effective therapeutic strategies for traumatic brain injury (TBI) remains a significant challenge in clinical practice. The unique properties of terahertz (THz) waves have sparked great interest for their potential in brain injury treatment. Here, we generated a stable and uniform 0.22 THz wave field and applied it to treat TBI mice. THz wave treatment promoted significant neurobehavioral recovery at 24 h and 7 days after TBI. Bulk RNA-seq and single-nucleus RNA-seq revealed that THz waves modulated acute neuroinflammatory responses after TBI, as demonstrated by distinctive of gene expression profiles. Moreover, THz waves modulated the functions of astrocytes and microglia, altering their morphology and gene expression profiles and shifting their phenotypes from proinflammatory to anti-inflammatory states. These changes help maintain the integrity of the blood–brain barrier and prevent cell death after TBI. We also demonstrated that THz waves regulate neuroinflammation by directly inhibiting phospholipase A2 activity through resonant coupling. These phenomena were detected in injured mouse brains, cultured astrocytes, and microglia, and reduced the release of arachidonic acid and its metabolites. These mechanisms and effects were also observed in human astrocytes and microglia, suggesting the potential application of THz wave therapy in humans. This study demonstrated that THz waves alleviate acute neuroinflammatory responses by modulating glial cell functions and promotes functional recovery following TBI in mice. These findings indicate that THz therapy may represent as a valuable neurotherapeutic tool.

## Introduction

Traumatic brain injury (TBI) remains a major cause of mortality and disability worldwide, and developing effective therapeutic strategies for brain repair remains a significant challenge. The pathophysiological response to TBI is characterized by an initial mechanical injury followed by secondary injury driven primarily by inflammation [1,2]. Immediately after TBI, damaged brain tissue releases signals that activate astrocytes and microglia and recruit peripheral immune cells to the injury site. These cells release a variety of cytokines and chemokines, initiating an inflammatory cascade that is necessary for debris clearance but can also lead to further neural damage and promote neuroregeneration [3,4]. Thus, developing immunomodulatory therapies that regulate glial cell function is crucial for recovery from TBI. Noninvasive therapies could represent significant advancements in TBI treatment. For example, photobiomodulation therapies with near-infrared light offer the potential to control inflammation and facilitate recovery processes [5]. However, further research is needed to elucidate the underlying mechanisms, and the full spectrum of electromagnetic waves should be explored to optimize noninvasive therapeutic strategies for TBI.

The exploration of novel therapeutic modalities for TBI has generated interest in recently extensively studied electromagnetic spectrum frequencies, particularly terahertz (THz) waves. Despite the relatively nascent stage of research into their biomedical applications, the unique properties of THz waves have sparked interest in their potential implications and underlying mechanisms in the treatment of brain injuries [6]. THz waves are electromagnetic radiation with frequencies ranging from 0.1–10 THz. THz waves have also shown promising applications in the biomedical field because of their unique physical characteristics [7]. Most biomolecular oscillations, dipole rotations, and interactions facilitated by hydrogen bonding and van der Waals forces are known to be synchronized with THz wave frequencies [8–10]. THz biotechnology is emerging as a promising interdisciplinary approach for the detection, imaging, and diagnosis of various medical conditions [11–13]. Owing to the electrical activity and susceptibility of neuronal membranes to electromagnetic fields, the effects of THz waves on the brain have attracted extensive research interest [14,15].

Preliminary studies have suggested that THz waves can influence cellular behaviors such as proliferation and differentiation [16–18]. Additionally, neural activities, neurotransmitters secretion, and the growth of neuronal somata and protrusions can be regulated by THz waves [19–23]. Although the precise mechanisms remain under investigation, the possibility of stimulating repair mechanisms at the cellular level presents a novel approach to aiding recovery from brain injury. It has also been reported that THz waves can induce a wound response in mouse skin at the genetic level [24]. Furthermore, THz waves interact with vibrational modes of biomolecules, such as glucose, ATP, and specific ion channels [25,26]. These effects could be leveraged to influence the activity of specific molecules involved in the brain’s response to injury. Modulating the activity of such molecules or enzymes might help reduce inflammation, promote repair, or even mitigate the effects of neural damage [27,28]. In this study, we introduce uniformly distributed 0.22 THz pulse waves to treat a mouse model of TBI induced by stab injury. We found that treatment with THz waves modulated glial cell function and neuroinflammatory responses, significantly reducing damage and promoting the recovery of neurobehavioral functions following TBI. These data indicate that terahertz therapy may become a valuable tool in neurotherapeutic treatment, complementing existing treatments and offering new hope for recovery in patients with TBI.

## Methods

### Mice

Seven-week-old male C57BL/6J mice were purchased from the Animal Center of the Army Medical University and housed in a standardized environment with 2-5 mice/cage. The mice were given food and water ad libitum, maintained on a 12-h light-dark cycle and allowed to acclimatize for one week before the experiment. The animal handling and experimental manipulations were approved by the Animal Specialty Committee of the Army Medical University (AMUWEC20210385).

### Brain cortex stab injury

To generate a cortical injury model, 8-week-old mice were anesthetized intraperitoneally with tribromoethanol (20 mg/mL, Nanjing AIBI Bio-Technology Co., Ltd., Cat# M2920, Nanjing, China) at a dose of 0.2 mL/10 g body weight. Then, the head fur was removed using depilatory cream, after which the skin was disinfected with iodine and incised along the midline to expose the skull. A craniotomy was performed on the right side of the skull to create a circular opening of approximately 4–5 mm in diameter. A 3-mm-long linear cortical injury was created stereotaxically in the right hemisphere. The incision was made perpendicular to the sagittal suture, centered at anteroposterior (AP) −1.0 mm, spanning mediolateral (ML) 1.0 to 4.0 mm at a depth of 0.5 mm (dorsoventral, DV = −0.5 mm, measured from the dural surface). Based on the mouse brain atlas (Paxinos and Franklin, 4th edition), this injury specifically targeted the primary somatosensory cortex (S1), encompassing the hindlimb and trunk regions, as well as the lateral secondary somatosensory cortex (S2). Once THz wave treatment was completed, the autologous bone flap was replaced to cover the craniotomy site, and the skin was sutured. For postoperative care, the mice were maintained on a 37 °C heating pad until they completely recovered from anesthesia. The mice were then returned to their home cages for subsequent experimental procedures.

### THz system and mouse treatment

The THz system consisted of a THz power source, a high-voltage power supply, and a computer-controlled module. The THz power source included a solid-state excitation source, a folded-waveguide traveling-wave tube (FWG-TWT), and a radiating antenna. Briefly, the solid-state excitation source first generated an RF signal, which was upconverted through a frequency-multiplier chain to 0.22 THz and then injected into the FWG-TWT as the seed signal. The high-voltage power supply energized the electron gun of the tube to produce an electron beam. As the beam traversed the folded-waveguide slow-wave structure, its axial velocity was matched to the phase velocity of the THz wave propagating in the structure, enabling beam-wave interactions that transferred energy from the electron beam to the THz signal to amplify its power. The amplified THz signal was then delivered through the output waveguide and radiated by a horn antenna toward the target region of the mouse head.

The head of mouse was immobilized such that the center of the traumatic injury was aligned to the central axis of the antenna at a vertical distance of 10 cm. The irradiation parameters were as follows: a carrier frequency of 0.22 THz, a pulse repetition frequency (PRF) of 1,000 Hz, and a duty cycle of 50%. The average power density at the wound surface was maintained at 20 mW/cm², with a treatment duration of 30 minutes. Changes in temperature at the irradiation site of the mice were monitored during THz irradiation using a thermometer (TA612C, Suzhou TASI Electronics Co., Ltd., China).

### Neural behavioral tests

A battery of four neural behavioral tests was performed at 24 h and 7 days after THz wave treatment to evaluate the functional and emotional outcomes of TBI.

#### Open field test (OFT)

Spontaneous locomotor activity and anxiety-like behavior were monitored by an OFT in a Multi Conditioning System (TSE Systems, Bad Homburg, Germany). Mice were introduced individually into the center of a black, enclosed arena (30 × 30 × 30 cm) insulated from external stimuli, and movement was recorded automatically for 5 min. The distance traveled and the time spent in specific zones were recorded.

#### Elevated plus maze (EPM)

Anxiety-like behavior was evaluated using an apparatus comprising two open arms (each 30 × 5 cm with 1 cm ledges) and two enclosed arms (each 30 × 5 × 15 cm) extending from a central platform that was elevated 50 cm above the floor (RWD Life Science, Shenzhen, China). The mice were introduced to the center of the maze, oriented toward a closed arm, and their movement was tracked for 5 minutes. The numbers of entries into and time spent in the open arms were quantified using the SMART 3.0 video tracking system (Panlab, Barcelona, Spain).

#### Beam Balance Test (BBT)

Fine motor coordination and balance deficits were evaluated as previously described [29]. The mice were trained to traverse a narrow-suspended beam 100 cm in length, and 6 mm in width to reach a darkened safety box. The apparatus was elevated 50 cm above the surface. Following a 2-day training period, testing was conducted 1 day post-injury. The performance was rated on a 7-point scale based on limb placement and balance maintenance as follows: **0**, stable posture with normal balance; **1**, grasping the lateral side of the beam; **2**, hugging the beam and one limb slipping; **3**, hugging the beam with two limbs slipping or spinning on the beam (>30 s); **4**, attempting to balance but falling (>20 s latency); **5**, attempting to balance but falling (>10 s latency); and **6**, no attempt to balance or hang on to the beam (<10 s). Lower scores indicate superior neurological function.

#### Tail Suspension Test (TST)

Depression-like behavior was assessed via TST. The mice were suspended by adhesive tape attached to their tail approximately 2 cm from the tip, and the head was elevated ∼20 cm above the surface. The total duration of immobility, defined as the complete cessation of limb and body movements, was quantified during the final 4 min of the 6-min session.

### Bulk RNA sequencing and data analysis

Mice were exposed to THz waves for 30 min immediately following TBI induction. At 6 h post-irradiation, the ipsilateral cortex encompassing both the injury epicenter and the surrounding perilesional zone was dissected. The isolated tissues were homogenized in TRIzol reagent (RNAiso Plus, Takara Bio, Shiga, Japan). RNA integrity was verified using an Agilent 2100 Bioanalyzer (Agilent Technologies, Santa Clara, CA, USA). Poly(A)-enriched cDNA libraries were constructed using the TruSeq Stranded mRNA Library Prep Kit (Illumina, San Diego, CA, USA) and sequenced on the Illumina NovaSeq 6000 system (Illumina, San Diego, CA, USA) to generate 150 bp paired-end reads by Nanjing Personal Gene Technology Co., Ltd. (Nanjing, China). Clean reads were aligned to the reference genome using HISAT2, and gene abundance was quantified using featureCounts. Differential expression analysis was performed using the DESeq2 R package, with significance defined as *P* < 0.05 and |log_2_(fold change)| > 0.58. Volcano plots were generated to visualize the overall distribution of differentially expressed genes (DEGs). Functional enrichment analysis of the DEGs was conducted using the Kyoto Encyclopedia of Genes and Genomes (KEGG) database to identify representative pathways related to inflammatory responses and neural injury/repair among the top 10 significantly enriched terms. A heatmap was constructed at https://www.bioinformatics.com.cn (last accessed on 10 Dec 2024), an online platform for data analysis and visualization.

### Single-nucleus RNA-sequencing (snRNA-seq)

#### Nucleus isolation and library construction

Cortical tissue was collected 6 h post-THz wave treatment. Owing to the limited yield of cells from individual mouse tissue samples and to meet the minimum required cell input for single-cell library preparation, a pooling strategy was used. Cortical samples from four individual mice within the same group were pooled together to generate one composite sample. This composite sample was then subjected to nuclei dissociation and library preparation. Briefly, frozen tissue samples were homogenized in a lysis buffer containing 0.05% NP-40 using a glass Dounce homogenizer. Nuclei were purified using density gradient centrifugation by laying the homogenate onto a 29% Optiprep cushion and centrifuging at 10,000 × *g* for 30 min. The purified nuclei were resuspended in Nuclei Resuspension Buffer (10x Genomics, Pleasanton, CA, USA) at a concentration of approximately 1,000 nuclei/μL. snRNA-seq libraries were constructed using the DNBelab C4 system (MGI Tech Co., Ltd., Shenzhen, China). Sequencing was performed on the MGISEQ-T7 platform with paired-end 100 bp reads (services provided by Bioyi Biotechnology Co., Ltd., Wuhan, China).

#### Data processing, clustering, and cell type annotation

The raw sequencing data were processed using DNBelab_C software (v2.1.3), and the reads were aligned to the reference genome. After removing doublets (scDblFinder, v1.20.2) and low-quality nuclei (total number of genes <200 or> 8,000; mitochondrial content > 20%), downstream analysis was performed using Seurat (v5.3.0). The data were log-normalized, scaled, and batch-corrected using Harmony. Dimensionality reduction was visualized using uniform manifold approximation and projection (UMAP). We used SingleR (v1.0.6), with seven reference datasets, to automate cell type identification. Changes in cell-type composition were evaluated by calculating the proportion of each cell type across groups.

#### Functional enrichment analysis

To elucidate the biological functions of DEGs in specific cell lineages, we performed Gene Ontology (GO) enrichment analysis with a focus on biological processes (BPs). This analysis was conducted separately for excitatory neurons, interneurons, astrocytes, and microglia at https://www.bioinformatics.com.cn (last accessed on 10 Dec 2024).

#### Differential expression and intersection analyses

To identify pathology-related and treatment-responsive transcriptional changes, differential expression analysis was performed using the Wilcoxon rank-sum test with the FindMarkers function. We specifically compared gene expression profiles for the TBI vs. CON groups and the TBI+THz vs. TBI groups. To screen for key genes involved in the therapeutic effect, an intersection analysis was performed by construction of a Venn diagram to identify overlapping DEGs shared between the two comparisons (min.pct ≥ 0.2; *P* < 0.05; |log2FC| ≥ 0.25). The expression patterns of these intersecting DEGs were visualized using a heatmap plotted at https://www.bioinformatics.com.cn (last accessed on 10 Dec 2024).

### Immunofluorescence staining and quantitative analysis

Twenty-four hours after THz wave treatment, brains were collected for immunofluorescence staining. Specifically, the mice were transcardially perfused with ice-cold PBS and 4% paraformaldehyde (PFA). The brains were harvested, post-fixed in 4% PFA for 24 h, and cryoprotected in 30% sucrose. Coronal sections (30 μm thick) were prepared using a cryostat.

To assess the activation and morphology of astrocytes and microglia in the perilesional cortex, immunofluorescence staining of brain sections was performed. Briefly, following permeabilization with 0.3% Triton X-100 and blocking with 5% bovine serum albumin, the sections were incubated overnight at 4 °C with primary antibodies against GFAP (for astrocytes; rabbit polyclonal, 1:300; Dako/Agilent Technologies, Cat# Z0334; RRID: AB_10013382) and IBA1 (for microglia; rabbit polyclonal, 1:300; Fujifilm Wako, Cat# 019-19741; RRID: AB_839504). After washing, the sections were incubated with species-specific fluorophore-conjugated secondary antibodies (Alexa Fluor™ 555, 1:500; Invitrogen; Cat# A31572; RRID: AB_162543) for 1 h at room temperature. Nuclei were counterstained with DAPI (Beyotime Biotechnology, Shanghai, China). Images were captured using a Leica TCS SP5 confocal microscope (Leica Microsystems). For quantitative analysis, the proportion of astrocytes or microglia was calculated as the ratio of the number of GFAP^+^ or IBA1^+^ cells, respectively, to the total number of DAPI-stained nuclei. Fiji ImageJ software with the NeuronJ and Sholl plugins was used to quantify the process length and morphological complexity of the astrocytes and microglia. Individual glial cells with intact soma and processes were selected from the perilesional zone. Images were thresholded and binarized to isolate cell structures with the NeuronJ plugins. Based on these processed images, the process length was quantified. The Sholl Analysis plugin was then applied to create a series of concentric circles (radii increasing in steps of 5 μm) centered on the cell soma. The number of process intersections with each concentric circle was counted to assess process ramification complexity.

To evaluate the astrocytic coverage of blood vessels, dual labeling with *Lycopersicon esculentum* lectin (LEL) and GFAP was performed. The sections were first incubated with biotinylated LEL (10 μg/mL, Vector Laboratories, Cat# B-1175-1) for 30 min at room temperature, after which they were incubated with iFluor^TM^ 488-conjugated streptavidin (10 μg/mL, AAT Bioquest®, Cat# 16955). The sections were subsequently incubated with an anti-GFAP primary antibody (rabbit polyclonal, 1:300; Cat# Z0334) and an Alexa Fluor-conjugated secondary antibody (Alexa Fluor™ 555, 1: 500; Invitrogen; Cat# A31572). Astrocytic coverage of blood vessels was defined as the percentage of the lectin-stained vascular surface area that colocalized with GFAP staining.

To evaluate the perivascular polarization of astrocytic endfeet, the brain sections were incubated with an anti-aquaporin-4 (AQP4) primary antibody (1:300; Sigma-Aldrich; Cat# HPA014784; RRID: AB_1844967) at 4 °C overnight, followed by an Alexa Fluor 488-conjugated secondary antibody (1:500; Invitrogen; Cat# A21206; RRID: AB_2535792). Images were acquired using a confocal microscope under identical laser power and gain settings. AQP4 polarization was quantified in Fiji/ImageJ by drawing linear regions of interest (ROI) perpendicular to the vascular axis. The fluorescence intensity along these lines was measured to characterize the distribution of AQP4. The mean fluorescence intensity at the vascular site (representing the perivascular endfeet) was subsequently calculated, while the background intensity was sampled from the adjacent parenchyma at a consistent distance of 5 μm from the vessel wall. The polarization index was defined as the difference between the mean vascular intensity and the parenchymal background intensity. This value serves as a quantitative metric for AQP4 enrichment at the endfeet, with a higher value indicating more pronounced perivascular polarization.

### Quantitative real-time PCR (qRT-PCR)

Total RNA was isolated from the injured cortical tissues of mice in each group 0, 3, 12, and 24 h after THz irradiation using TRIzol reagent (TaKaRa, Tokyo, Japan) according to the manufacturer’s protocol. cDNA was subsequently synthesized using a reverse-transcription PCR kit (TaKaRa, Tokyo, Japan). The mRNA expression levels of selected genes were measured using a Bio-Rad IQ5 detection system (Bio-Rad, Hercules, CA, USA) with specific primers (listed in Supplementary Table 1). Relative gene expression was normalized to that of *Gapdh*, and fold changes in expression were calculated using the 2^-ΔΔ*CT*^ method [30].

### Evaluation of apoptosis

Mice received THz waves for 30 min immediately after TBI induction. At 24 h post-injury, apoptosis in the injured cortex was evaluated by a terminal deoxynucleotidyl transferase dUTP nick end labeling (TUNEL) staining of brain sections using an *In Situ* Cell Death Detection Kit, Fluorescein (Roche Diagnostics, Mannheim, Germany). The mice were perfused transcardially with ice-cold PBS followed by 4% PFA. The brains were post fixed overnight, cryoprotected in 30% sucrose, and sectioned into 30-μm coronal slices. Frozen sections were permeabilized with 0.1% Triton X-100 and 0.1% sodium citrate for 2 min on ice, followed by incubation with the TUNEL reaction mixture for 60 min at 37 °C in the dark. Nuclei were counterstained with DAPI (Beyotime Biotechnology, Shanghai, China). Images were acquired using a Leica TCS SP5 confocal microscope (Leica Microsystems, Wetzlar, Germany). The percentage of apoptotic cells in the perilesional zone was calculated as the ratio of the number of TUNEL-positive cells to the total number of DAPI-stained nuclei.

### Analyses of neurotransmitters, Arachidonic Acid (ARA) and its metabolites

Cortical tissue samples were harvested immediately after 30 minutes of THz wave treatment. Neurotransmitters, ARA and its metabolites were subsequently analyzed by Suzhou Panomix Biomedical Tech Co., Ltd. (Suzhou, China). After sample preparation, quantification was performed using liquid chromatography-tandem mass spectrometry (LC-MS/MS). For neurotransmitter analysis, tissue samples were homogenized in 100 μL of 2% formic acid (TCI, Tokyo, Japan) in methanol (Thermo Fisher Scientific, Waltham, MA, USA) using a high-throughput tissue grinder (55 Hz, 60 s), followed by the addition of 400 μL of water and a second grinding cycle (55 Hz, 60 s). The homogenates were subsequently centrifuged at 12,000 rpm for 10 min at 4 °C, after which the supernatants were filtered through a 0.22-μm membrane. Chromatographic separation was achieved on an ExionLC system (SCIEX, Framingham, MA, USA) equipped with an ACQUITY UPLC® HSS T3 column (2.1 × 150 mm, 1.8 μm; Waters Corporation, Milford, MA, USA) maintained at 40 °C. The mobile phases consisted of water (A) and methanol (B), both of which contained 0.1% formic acid, delivered at 0.25 mL/min for gradient elution (0–2 min, 5% B, increasing to 95% B at 7 min). Mass spectrometric detection was performed on a QTRAP 6500+ system (SCIEX, Framingham, MA, USA) in multiple reaction monitoring (MRM) mode with an electrospray ionization (ESI) source temperature of 500 °C.

For the analysis of ARA and its metabolites, 30 mg of tissue was extracted using a solid-phase extraction protocol. The samples were mixed with a BHT protein precipitation agent and internal standards, followed by centrifugation (14,000 rcf, 10 min, 4 °C). The supernatants were subsequently purified using Oasis HLB 96-well plates (Waters Corporation, Milford, MA, USA), eluted with methanol, dried under nitrogen, and reconstituted. Analysis was conducted on an Agilent 1290 Infinity LC system (Agilent Technologies, Santa Clara, CA, USA) coupled to a QTRAP 5500 mass spectrometer (SCIEX, Framingham, MA, USA). Analytes were separated on an ACQUITY UPLC BEH C18 column (2.1 × 50 mm, 1.7 μm; Waters Corporation, Milford, MA, USA) using a gradient of water (0.1% formic acid) and acetonitrile (0.1% formic acid) at a flow rate of 400 μL/min. Detection was performed in negative ESI mode (source temperature, 500 °C; ion spray voltage, −4500 V).

For both assays, data acquisition and processing were performed using MultiQuant 3.0.2 software (SCIEX, Framingham, MA, USA). Metabolites were quantified using calibration curves constructed with authentic standards and normalized to the isotope-labeled internal standards, which were purchased from Cayman Chemical (Ann Arbor, MI, USA).

### Phospholipase A2 (PLA2) activity assay

PLA2 activity in the injured cortex or cultured cells was assessed immediately following THz wave treatment using a PLA2 Activity Assay Kit (Bioleaper, Shanghai, China), according to the manufacturer’s instructions. Briefly, fresh cortical tissues or cells were weighed and homogenized in ice-cold extraction buffer (1:10 w/v). The homogenates were subsequently centrifuged at 10,000 × g for 5 min at 4 °C. The supernatant was collected and subjected to ultracentrifugation at 100,000 × g for 30 min at 4 °C. The resulting pellet was resuspended in resuspension buffer. This assay is based on the reaction of free thiols, generated by PLA2-mediated hydrolysis, with DTNB to form a chromogenic product. Samples (20 μL) were mixed with the reaction working solution (180 μL) and incubated at 37 °C for 10 min. The absorbance was then measured at 412 nm using a multimode microplate reader (Tecan, Männedorf, Switzerland). PLA2 activity was calculated on the basis of the net absorbance (Δ*A* = *A_test_* – *A_control_*), reaction time, and sample protein concentration determined by a BCA assay and is expressed as nmol/min/mg protein.

### Cell culture

Mouse C8-D1A astrocytes were obtained from ATCC (Rockville, MD, USA). The human astrocyte cell line SVG p12 and microglial HMC3 were purchased from Shanghai Fuheng Biotechnology (Shanghai, China) and Wuhan Pricella Biotechnology (Wuhan, China), respectively. The cells were maintained in their respective basal media: DMEM (Gibco, Thermo Fisher Scientific) for C8-D1A and SVG p12 cells; RPMI 1640 (Gibco) for N9 microglial cells; and MEM (Pricella, Cat# PM150410) for HMC3 cells. All media were supplemented with 10% fetal bovine serum (FBS; PAN-Biotech, Cat# ST30-3302P) and 1% penicillin-streptomycin (Beyotime, Shanghai, China; Cat# C0222). The cells were cultured at 37 °C in a humidified atmosphere containing 5% CO_2_. The medium was changed every 2–3 days, and the cells were passaged upon reaching 80–90% confluence.

### In vitro scratch assay and THz wave treatment

For scratch injury model, cells were seeded into 35 mm culture dishes and grown to confluence. To simulate mechanical injury, a sterile 200 μL pipette tip was used to scratch the monolayer in a grid pattern (two pairs of perpendicular parallel lines, resembling a hashtag). After the scratch was generated, the wells were gently washed with PBS to remove detached cell debris and replenished with fresh medium. The cultures were immediately subjected to THz waves. Cells were subsequently harvested or analyzed at the indicated time points post-irradiation to assess PLA2 activity, cell viability and gene expression.

### Measurement of ARA levels in cultured cells by ELISA

ARA levels in cultured cells were quantified at 3 h post-THz wave treatment using an enzyme-linked immunosorbent assay (ELISA) kit (Jiangsu Meimian Industrial Co., Ltd., Cat# MM-926637O1, Jiangsu, China). Briefly, cells were harvested, washed, and resuspended in PBS at a density of approximately 1 × 10^6^ cells/mL. The suspension was sonicated to release the intracellular contents, and the supernatant was collected after centrifugation at 3000 rpm at 4 °C for 20 minutes. Standards and samples were added to microtiter wells precoated with an anti-ARA antibody, followed by the addition of HRP-conjugated ARA reagent. After incubation at 37 °C for 60 min and thorough washing, TMB substrates were added for color development. The reaction was terminated, and the absorbance was measured at 450 nm within 15 minutes. ARA concentrations were determined from the standard curve and normalized to total protein content, and the results are expressed as pmol/g protein.

### Cell viability assay

Cell viability was assessed 24 h after THz wave treatment using an advanced cell counting kit-8 (CCK-8) (Zeta Life, Menlo Park, CA, USA; Cat# K009.500T). Briefly, C8-D1A cells were seeded in 96-well plates at a density of 1.2 × 10^4^ cells/well, and N9 cells were seeded at a density of 2.5 × 10^4^ cells/well. After allowing the cells to adhere overnight, they were exposed to THz waves and then incubated for 24 h, after which 10 μL of CCK-8 reagent was added to each well containing 100 μL of culture medium. The plates were incubated at 37 °C for 1 h in the dark. The absorbance was measured at 450 nm using a microplate reader (TECAN, Sunrise, Austria).

### Molecular dynamics (MD) simulations

Classical MD simulations were performed using GROMACS software [31]. The human pancreatic PLA complex (PDB ID: 3ELO), which was selected because of its high structural conservation across species (e.g., rats) [32], served as a representative model to investigate PLA2–substrate (glycerol) interactions. The simulation system was constructed using CHARMM-GUI and consisted of the PLA2 complex embedded in a lipid bilayer containing 55 DOPC molecules. The system was solvated with 2,391 TIP3P water molecules and neutralized with physiological ions (0.15 M; 5 K^+^ and 7 Cl^-^) in a periodic boundary box. Following 100 ns of equilibration at 303.15 K, the system was subjected to external electromagnetic fields at a frequency of 0.22 THz. To verify THz coupling, absorption spectra of key functional domains, specifically the hydrogen bonding network (Arg52 and Arg92) and the hydrophobic pocket (Cys49, Leu53, Glu88), were derived via the Fourier transform of the charge-current dipole velocity autocorrelation function [33]. Furthermore, the effect of THz wave treatment on the thermodynamic stability of the complex was quantified using the molecular mechanics/Poisson-Boltzmann surface area (MM-PBSA) method [34]. Changes in the nonbonded interaction networks, binding free energy (ΔG) and per-residue energy contributions were analyzed to evaluate variations in PLA2–substrate affinity.

## Statistical analysis

Statistical analyses were performed using GraphPad Prism (version 10.1.2, San Diego, CA, USA). Unless otherwise stated, parametric data are presented as the mean ± standard error of the mean (s.e.m), while nonparametric or ordinal data are expressed as medians with interquartile ranges (IQRs). The normality of the data distribution was verified using the D’Agostino-Pearson test or Shapiro-Wilk test, and the homogeneity of variance was assessed by the Brown-Forsythe test. For data meeting the assumptions of both normality and equal variance, a one-way analysis of variance (ANOVA) was conducted. Planned post-hoc comparisons were performed using Bonferroni’s multiple comparisons test. When the data met the assumption of normality but violated the homogeneity of variance, Welch’s ANOVA was applied, followed by the Tamhane T2 post hoc test. For data that failed to meet the assumption of normality, nonparametric Kruskal-Wallis test was applied, followed by a Dunn post hoc test or Mann-Whitney U test with the Bonferroni correction. *p* < 0.05 was considered to indicate statistical significance.

## Results

### Generation of a stable and uniform THz wave field

To examine the potential effects of THz waves on TBI, we generated 0.22 THz waves using a solid-state laser and a folded waveguide traveling-wave tube (FWG-TWT) for animal treatment (Fig. 1A). In general, the energy of THz field followed a gamma distribution manner after emission from the pyramidal horn antenna (Fig. 1B). However, at the center of exposed surface we obtained a stable and uniform THz wave field. The energy variation among the center area, which has a diameter of 3 mm in, was no more than 3.59% (Fig. 1C). The mice were stabbed with a surgical blade at the somatosensory cortex to a depth of 0.5 mm; to create an injury 3 mm in length. The injury region of the mouse brain was exposed to the 3 mm diameter center field. Finally, an average power density of 20 mW/cm^2^, as calculated, was used in the experiments. Changes in mouse cortical tissue temperature were monitored during THz wave treatment. The temperature was increased by less than 0.3 □ during the entire period (Fig. 1D), indicating that there was no significant heat shock stress in the cortex tissue.

**Fig. 1.**
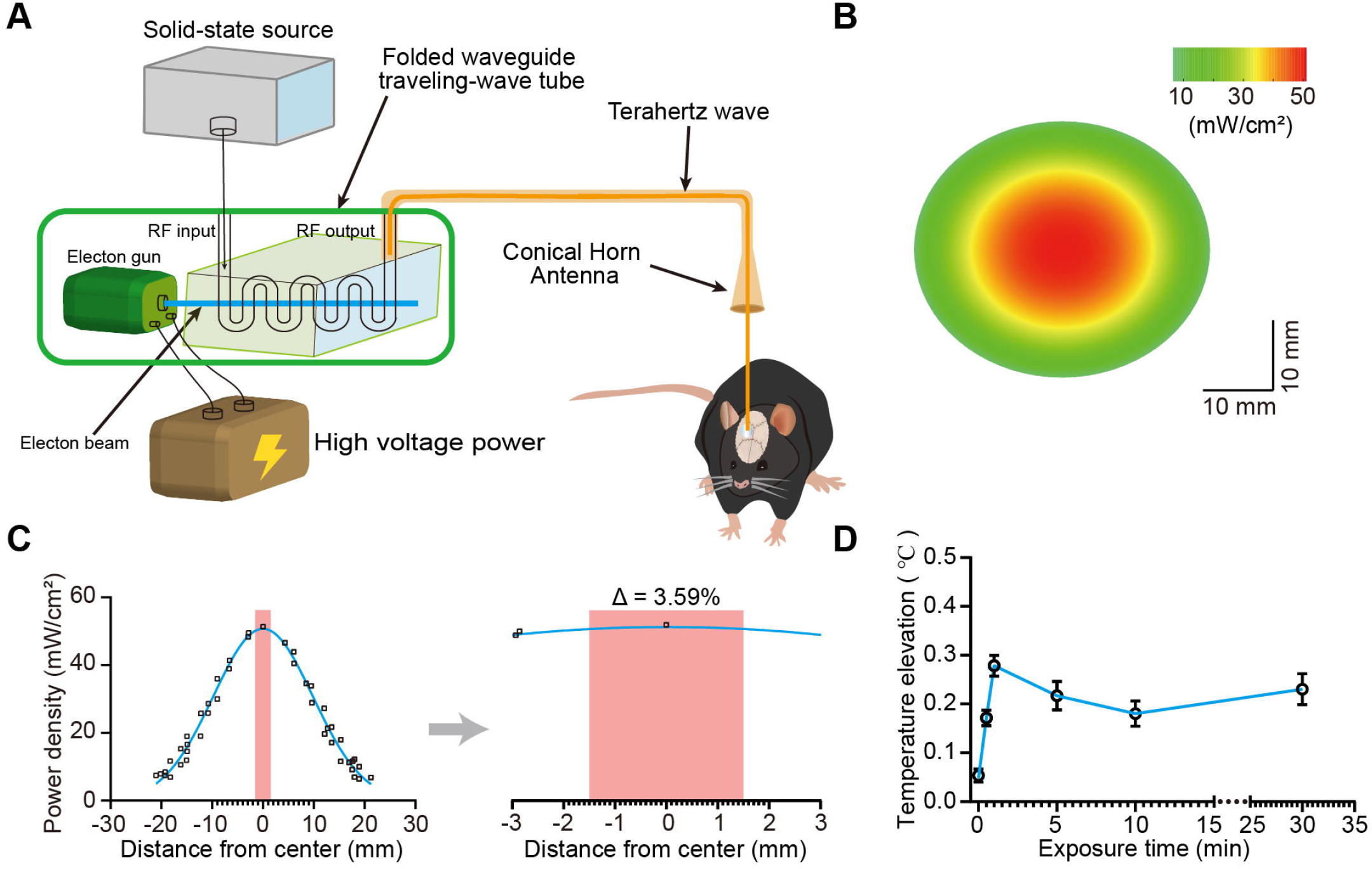
Experimental setup for THz wave treatment in a mouse TBI model. **(A)** Schematic illustration of the THz waves generation and delivery system. **(B)** The distribution of the THz wave beam power density. **(C)** The beam profile exhibits high uniformity across the 3 mm target area, with a marginal intensity drop of 3.59% at the edges compared to the center. **(D)** Temporal profile of cortical temperature changes at the wound site during THz wave treatment. The maximum temperature elevation remained below 0.5□. n = 6 mice per group.

### THz waves promoted neurobehavioral recovery of mice after TBI

Neurobehavioral disorders are among the most severe functional deficits following TBI. Thus, we first evaluated the effects of THz wave treatment on the neurobehavioral recovery of mice after TBI. As detected in the OFT at 24 h post-injury, we found that THz wave treatment markedly improved the active behavior of mice, which was suppressed by TBI. This conclusion was supported by the fact that the TBI-induced decreases in the total distance traveled, moving time, time spent in the center, and distance traveled in the center were reversed by THz wave treatment (Fig. 2A–E). In accordance with these results, we also found that THz wave treatment alleviated the TBI-induced anxiety-like behavior detected in the EMP test, which was proved by the increase in the total time spent and numbers of entries into the open arms (Fig. 2F–H). No changes were detected in the TST (Fig. 2I). However, the data from the BBT revealed that THz wave treatment improved TBI-induced movement dysfunction in mice (Fig. 2J). Importantly, these beneficial effects of THz waves on neurobehavioral recovery were sustained for seven days after treatment (Fig. 2K–R; Fig. S1A, B). Furthermore, we did not find any abnormal changes in uninjured mice after THz wave treatment.

**Fig. 2.**
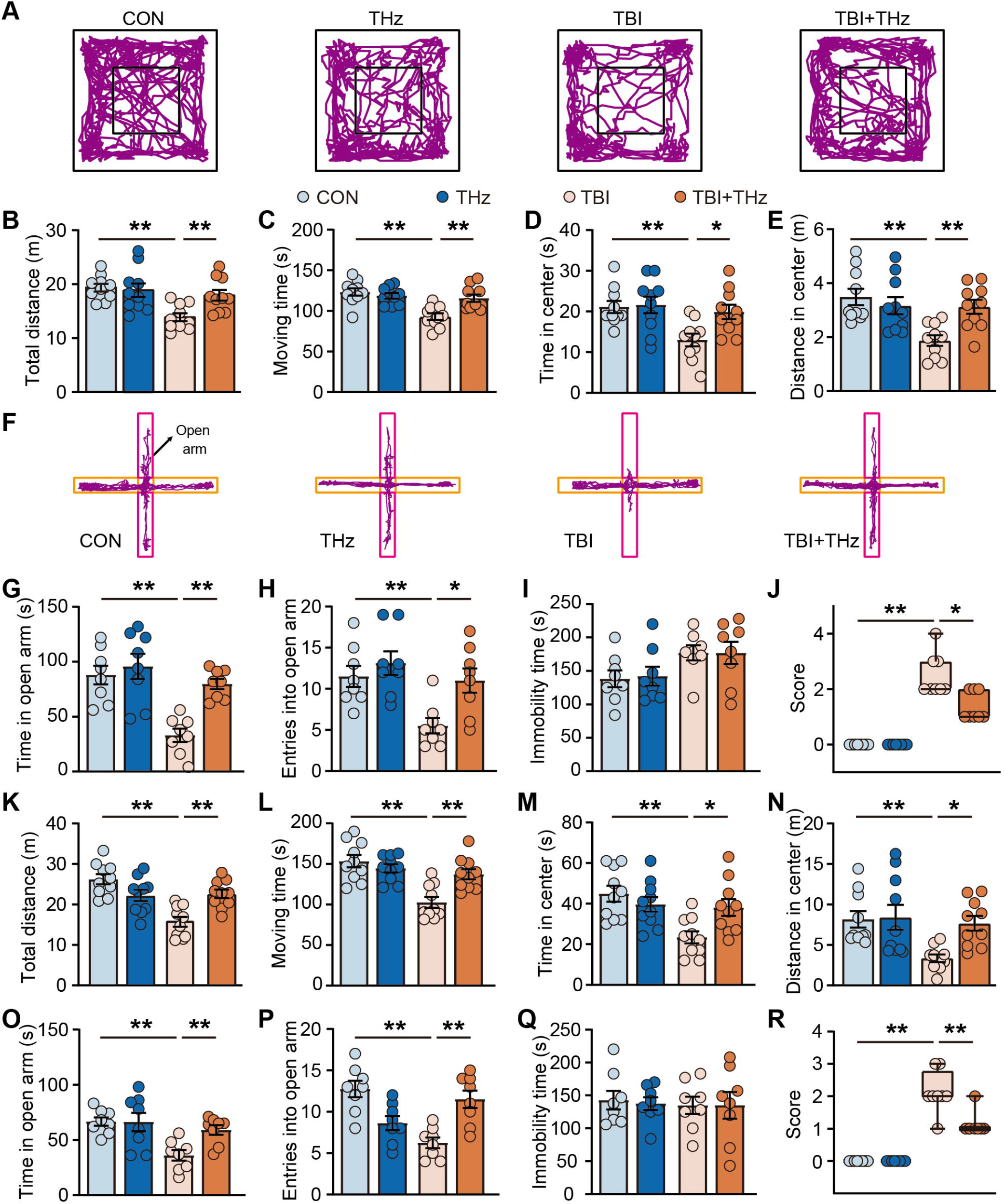
THz wave treatment promoted neural behavior recovery in TBI mice. (**A**–**E**) Open field test showing that THz waves significantly improved TBI induced decrease in the total distance (B), moving time (C), the time (D) and distance (E) in the center 24 h after THz wave treatment. *n* = 10 mice in each group. One-way ANOVA followed by Bonferroni’s multiple comparisons test. \**P*<0.05, \*\**P*<0.01. (**F**–**H**) Elevated plus maze showing that THz waves significantly relieved TBI induced decrease in the total time spent (G) and numbers of entries (H) into the open arms 24 h after THz wave treatment. *n* = 8 mice in each group. One-way ANOVA followed by Bonferroni’s multiple comparisons test. \**P*<0.05, \*\**P*<0.01. **(I)** Tail suspension test showing that the immobility time was not altered as detected 24 h after THz wave treatment. *n* = 8 mice in each group. One-way ANOVA followed by Bonferroni’s multiple comparisons test. **(J)** Balance beam test showing that THz waves significantly alleviated TBI induced increase in the score 24 h after THz wave treatment. *n* = 8 mice in each group. Kruskal-Wallis test followed by Mann-Whitney U test with Bonferroni correction (α=0.025, \**P*_Bonferroni_ <0.05, \*\**P*_Bonferroni_ <0.01). (**K**–**R**) Behavioral assessments showing that enhanced functional recovery in TBI mice 7 days after THz wave treatment. (K-N, P, Q) One-way ANOVA followed by Bonferroni’s multiple comparisons test. \**P*<0.05, \*\**P*<0.01. (O) Welch’s ANOVA followed by Tamhane T2 post-hoc test, \*\**P*<0.01. (R) Kruskal-Wallis test followed by Mann-Whitney U test with Bonferroni correction (α=0.025, \*\**P*_Bonferroni_ <0.01).

### Global transcriptomic profiling indicated that THz wave treatment alleviated neuroinflammation

To examine the effects of THz waves applied to the cortex at the molecular level, we detected changes in the global transcriptomic profile using bulk RNA-seq. Volcano plots were constructed to display the global transcriptomic shifts across the compared groups (Fig. 3A–C, Fig. S2A, B). The enriched genes were typically related to inflammation, such as the NF-κB signaling pathway (Fig. 3D, E). THz waves effectively ameliorated TBI-induced inflammation. THz wave treatment facilitated the transition from pathological inflammation to neural repair and effectively ameliorated TBI-induced inflammation (Fig. 3F). Furthermore, KEGG enrichment analysis of the DEGs among TBI vs. CON and TBI+THz vs. CON highlighted that the inflammatory signaling that was prevalent in TBI mice had largely subsided, suggesting that THz treatment shifted the cortical transcriptome toward a healthy homeostatic state (Fig. S2C). These DEGs included the chemokines *Cxcl3, Ccl3,* and *Ccl4*; cytokines that regulate astrocyte and microglial activation, such as *Tnfsf11, Saa1,* and *Saa3*; and other markers of inflammation, such as *Nlrp3, Tnfrsf25,* and *gdf15* (Fig. 3A–C). It suggested that THz wave treatment restored the cortical transcriptome toward a healthy homeostatic state. A comparison of the TBI+THz group to the TBI group revealed 480 DEGs, which were predominantly associated with inflammatory responses (Fig. 3C). These genes included the proinflammatory genes *Il20ra, Nlrp3, Tnfrsf25,* and *Tnfrsf13b* (Fig. 3C). Furthermore, many of these DEGs, including *Tnfsf11, Saa1, Saa3, Pycard, Tnfsf10, Itgal, Tlr1, Adm, Spp1,* and *Cd93*, play key roles in regulating functions of astrocytes and microglial cells (Fig. 3C). Additionally, most of these inflammatory factors were not identified as the DEGs in the TBI+THz vs. CON comparison, indicating that THz alleviated inflammatory responses (Fig. S2B). The expression of these genes during the early stage after TBI is critical for examining the functions of glial cells. Thus, we detected the expression of these key genes at 0 h and 3 h after TBI. Most of the proinflammatory genes induced by TBI, including *Tnfsf11, Saa1, Saa3, Tnfsf10, Tlr1, Il6, Il1*β*, and Tnf*, were downregulated by THz waves (Fig. 3G, H). Additionally, the expression of some anti-inflammatory factors, such as *Spp1*, increased after THz wave treatment (Fig. 3G, H).

**Fig. 3.**
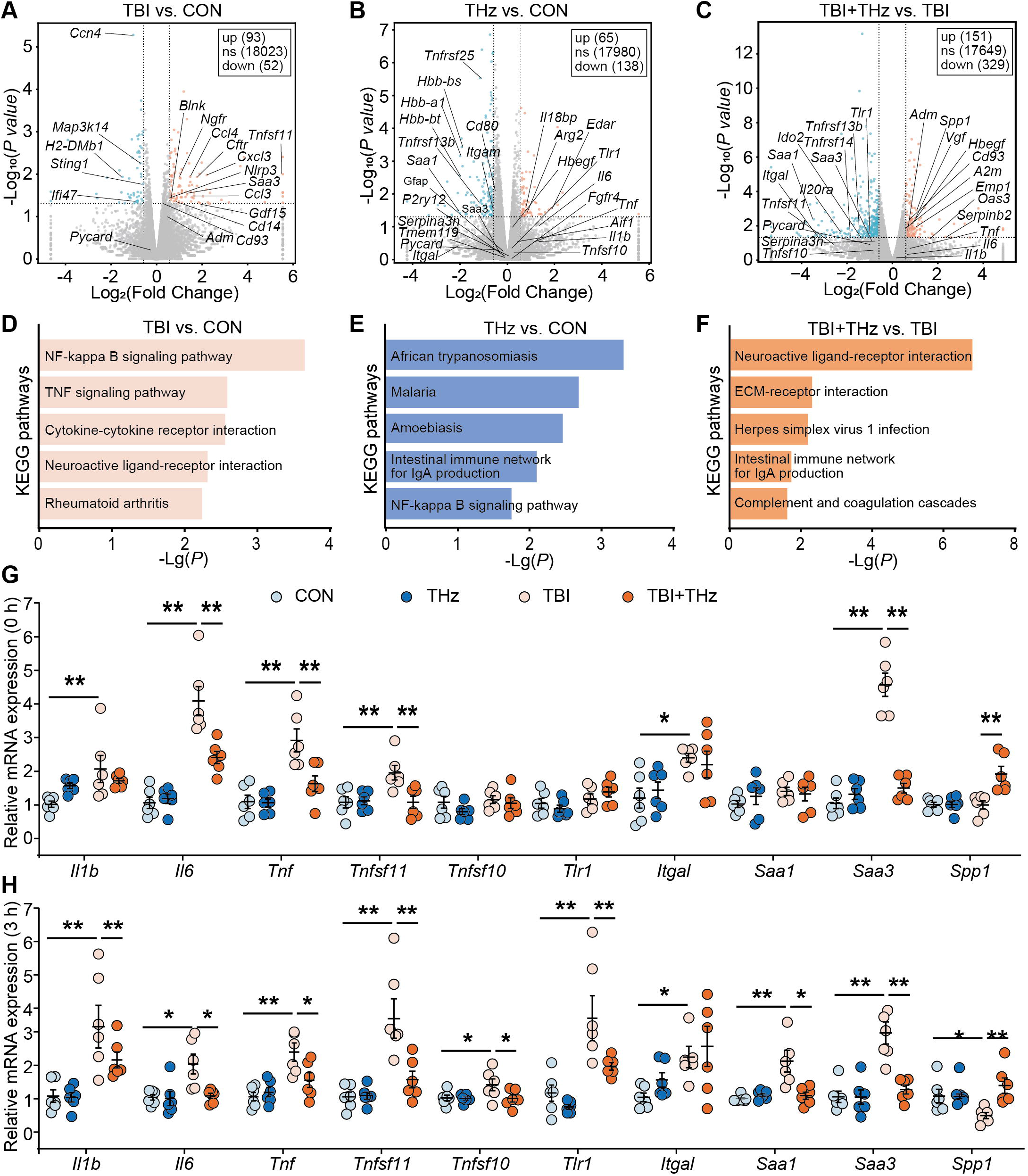
THz wave treatment altered transcriptomic changes related to neuroinflammation in cortex tissues. (**A**–**C**) Volcano plot showing DEGs between indicated groups. Gray dots represented genes with no significant difference, blue dots denoted down-regulated genes, and red dots represented up-regulated genes. *n* = 4 mice in each group. (**D**–**F**) Bar plot illustrating inflammation-associated terms significantly enriched among the top 10 KEGG pathways. (D) TBI vs. CON. (E) THz vs. CON. (F) TBI+THz vs. TBI. (**G**, **H**) Relative mRNA expression of vital inflammatory-related genes detected by qRT-PCR at 0 h and 3 h after THz wave treatment, respectively. *n* = 6 mice in each group. One-way ANOVA followed by Bonferroni’s post-hoc test was used for most genes. Welch’s ANOVA followed by Tamhane T2 test was used for *Itgal* (0 h and 3 h), *Il6* (3 h), and *Saa3* (3 h). Kruskal-Wallis test followed by Dunn’s post-hoc test was used for *Saa1* (3 h). \**P*<0.05, \*\**P*<0.01.

There were 20 overlapping DEGs between the TBI vs. CON and the TBI+THz vs. TBI comparisons (Fig. S2D). Most of these DEGs were associated with the release of damage-associated molecular patterns (DAMPs), the expression of which was induced by TBI but attenuated following THz wave treatment (Fig. S2E). Specifically, these DEGs include *Pir*, an oxidative stress sensor implicated in NF-κB activation [35]; *Serpina9*, a protease inhibitor that modulates B-cell functions [36]; and *Il20ra*, a cytokine receptor involved in inflammatory responses [37]. Additionally, several DEGs were associated with the promotion of tissue repair and functional recovery. For example, *Col5a3*, a collagen component critical for extracellular matrix reconstruction and tissue integrity; *Map3k14*, a central kinase for cell survival signaling; *Crh,* which is involved in the recovery of neuroendocrine resilience; and *Syndig1l*, a key regulator of postsynaptic differentiation of synapses related to TBI induced maladaptive plasticity. Taken together, these data demonstrated that THz waves exert broad anti-inflammatory effects by potently inhibiting DAMPs release and downstream inflammatory signaling.

### SnRNA-seq revealed that THz waves suppressed DAMPs and proinflammatory gene expression while promoting neural repair

To investigate the cell-type-specific effects of THz waves, we performed snRNA-seq. A total of 28 distinct cell clusters (C0–C27) were identified and classified into 7 major populations (Fig. 4A). The relative proportions of these clusters and populations shifted slightly across the experimental conditions (Fig. 4B, C). Excitatory neurons constituted the most abundant cell population identified. GO analysis of DEGs from the TBI+THz vs. TBI comparison revealed that THz waves modulated pathways critical for synaptic structural remodeling, functional integration and neuronal survival (Fig. 4D). Venn analysis of the DEGs in clusters C0, C1, and C2 across comparison groups revealed that TBI specifically upregulated the expression of DAMP-associated genes, including *Snca* and *Glce* in C0; *Arhgap10, Rimbp2, Cpne5,* and *Dtnb* in C1; and *Igf1r, Antxr1,* and *Ctif* in C2, many of which genes were subsequently downregulated following THz wave treatment (Fig. 4E, F). Additionally, THz waves downregulated multiple genes involved in the modulation of inflammation genes that were upregulated by TBI, including *Zmiz1, Cmss1, Zbtb16, Prkce, Actn4, Elmo1,* and *Rps6ka2* in C0; *Zmiz1, Cmss1, Zbtb16, Blnk,* and *Tspan5* in C1; and *Zmiz1, Iqgap2,* and *Abcc4* in C2 (Fig. 4F).

**Fig. 4.**
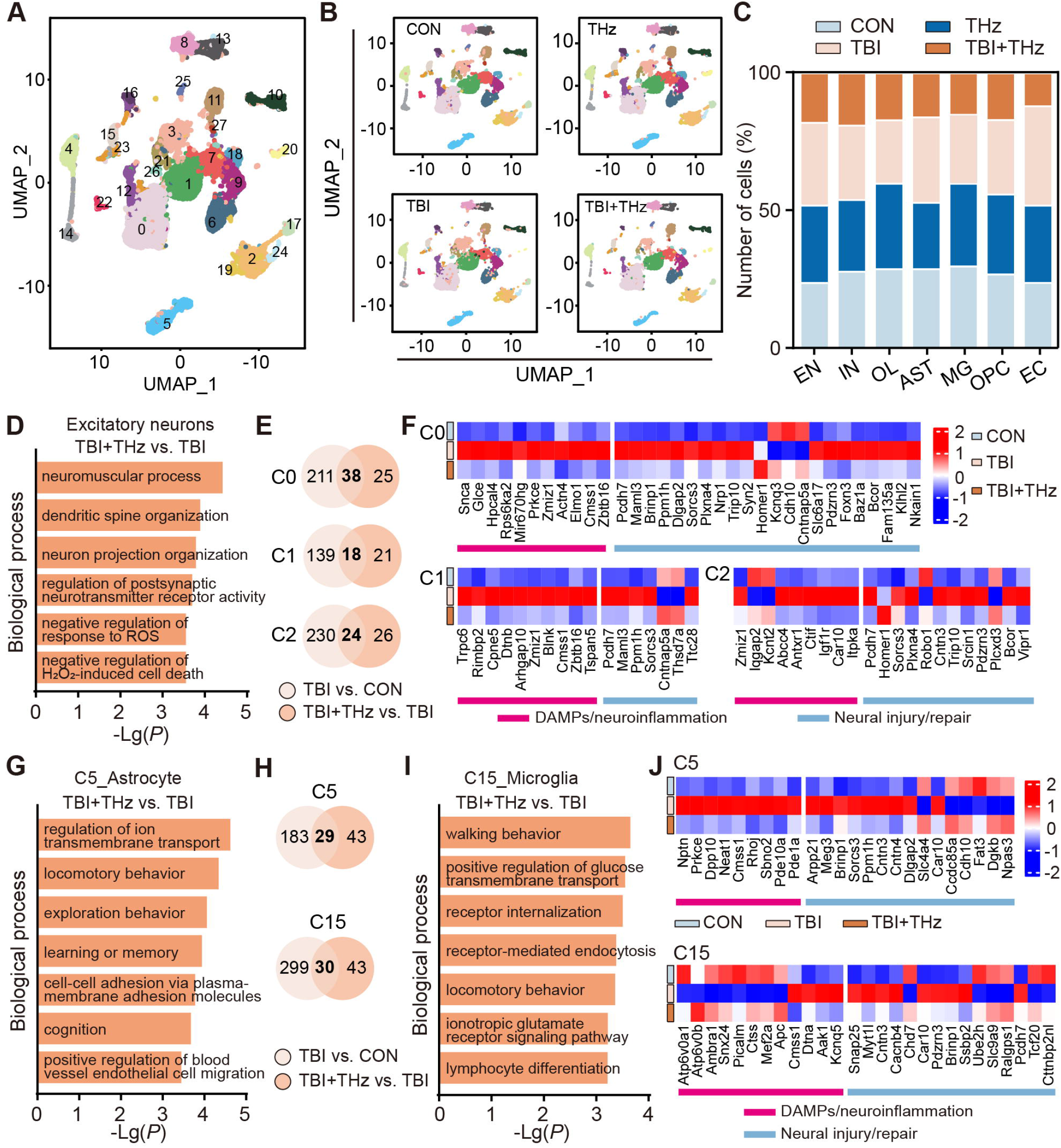
THz wave treatment orchestrated neural repair by attenuating DAMP-associated signaling. (**A**–**C**) Transcriptional landscape of the cortex tissue. (A) UMAP embedding of 28 cell clusters annotated into 7 major cell types: excitatory neurons (EN; C0-3, C6, C7, C9, C11, C12, C16-21, C24, C25, C27), interneurons (IN; C8, C10, C13), astrocytes (AST; C5), microglia (MG; C15), oligodendrocytes (OL; C4, C23, C26), oligodendrocyte precursor cells (OPC; C14), and endothelial cells (EC; C22). (B) UMAP plots stratified by experimental group. (C) Stacked bar plots quantifying the proportional distribution of cell types across groups. (**D**–**F**) Transcriptional remodeling in excitatory neurons. (D) GO biological process (BP) enrichment analysis of DEGs in TBI+THz vs. TBI. (E) Venn diagrams showing the overlap of DEGs between TBI vs. CON and TBI+THz vs. TBI comparisons across excitatory neuron subpopulations (C0–C2). (F) Heatmaps revealed that THz wave treatment reversed TBI-induced gene expression associated with DAMPs/neuroinflammation signaling and neural injury/repair. (**G**–**J**) THz wave treatment-mediated transcriptional remodeling in glial cells. (G, I) GO enrichment analysis of DEGs in astrocytes (C5) and microglia (C15). (H) Venn diagrams showing the overlap of DEGs between TBI+THz vs. TBI and TBI vs. CON comparisons in C5 and C15. (J) Heatmaps displaying the expression patterns of overlapping DEGs identified in (H). Color scales represent Z-score-normalized expression levels.

Additionally, THz waves reversed TBI-induced neurodegeneration. TBI activated a pronounced proapoptotic pathway, as evidenced by the upregulation of *Pcdh7* and *Sorcs3* in clusters C0, C1, and C2; *Maml3* and *Ppm1h* in C0 and C1; *Brinp1* in C0; and *Plcxd3* and *Vipr1* in C2. The expression of these genes was markedly attenuated by THz waves. Furthermore, THz waves increased the expression of neural repair-associated genes, including *Homer1* in C0 and C2; *Kcnq3* and *Cdh10* in C0; *Cntnap5a* in C0 and C1; and *Thsd7a* in C1(Fig. 4F). In interneuron-enriched clusters C8, C10, and C13, we observed similar neuroprotective effects of THz waves. For instance, THz waves restored the expression of genes associated with synaptic and axonal organization, such as *Cadm2* and *Cdh9* in C13 and *Cntnap5c* in C8, and neurovascular microenvironment remodeling-related genes, including *Galntl6* and *Ypel3* in C13(Fig. S3A, B).

In astrocyte cluster C5, THz waves led to broad enrichment of biological pathways associated with ion homeostasis, blood–brain barrier (BBB) integrity, and neurobehavioral processes (Fig. 4G). TBI induced a “reactive–inflammatory” state marked by the upregulation of DAMP receptor genes (e.g., *Nptn*) and proinflammatory genes (*Prkce, Dpp10, Neat1, Cmss1, Rhoj* and *Sbno2*). TBI also induced the expression of genes related to neurodegenerative molecular signature (*Arpp21, Meg3, Brinp1, Sorcs3* and *Ppm1h*) and reduced the expression of genes encoding synaptic adhesion molecules (*Cntn3, Cntn4* and *Dlgap2*). Critically, THz waves reversed these pathological shifts by altering the expression of genes related to astrocyte homeostasis (*Slc4a4, Car10* and *Ccdc85a*), which are essential for maintaining pH stability and BBB integrity. This was accompanied by increased the expression of genes involved in cytoskeletal stability and neurite outgrowth (*Cdh10, Fat3* and *Dgkb*) and the astrogenesis-related gene (*Npas3*) (Fig. 4H, J).

Similarly, in microglial cluster C15, THz wave treatment led to predominant enrichment in biological pathways associated with receptor-mediated endocytic trafficking, and the orchestration of neuro-immune coordination (Fig. 4I). TBI induced a proinflammatory shift characterized by the suppression of autophagic flux (*Atp6v0a1, Atp6v0a1b, Ambra1* and *Snx24*), transcytosis *(Picalm*), and lysosomal regulation (*Ctss*). Consequently, immune regulatory mechanisms were disrupted by downregulation of the expression of the NLRP3 repressor gene *Mef2a* and the NF-κB inhibitor gene *Apc* and upregulation of proinflammatory genes (*Cmss1*, *Dtna*, *Aak1* and *Kcnq5*). THz waves largely reversed these inflammatory changes. THz waves also restored autophagic clearance, and suppressed the expression of markers associated with apoptosis and BBB disruption (*Brinp1, Pcdh7, Car10, Pdzrn3, Ssbp2* and *Ube2h*) (Fig. 4J). Collectively, these data indicated that THz waves not only suppressed inflammation but also orchestrated a comprehensive multicellular transcriptomic reset, reprogramming both neuronal and glial states from those associated with injury pathology to a reparative, homeostatic phenotype.

### THz waves modulated glial cell functions and reduced the expression of inflammatory factors

Glial cell morphology is an important indicator of glial cell functions. TBI increased the number of GFAP^+^ astrocytes and led to the significant loss of astrocytic processes (Fig. 5A, B). However, THz waves rescued astrocytic process plasticity after TBI, as demonstrated by the increase in the total process length, number of branches, and territory of astrocytes (Fig. 5A, C–E). The functions of glial cells are strongly influenced by cytokines secreted early after injury. We found that the expression of *Gfap*, *Serpina3n* and *Hbegf*, which play important roles in initiating the activation of astrocytes, was increased by THz wave treatment as early as 0 h and 3 h after treatment in TBI mice (Fig. S4A). These results indicated that THz waves promoted the early activation of astrocytes to their protective functions.

**Fig. 5.**
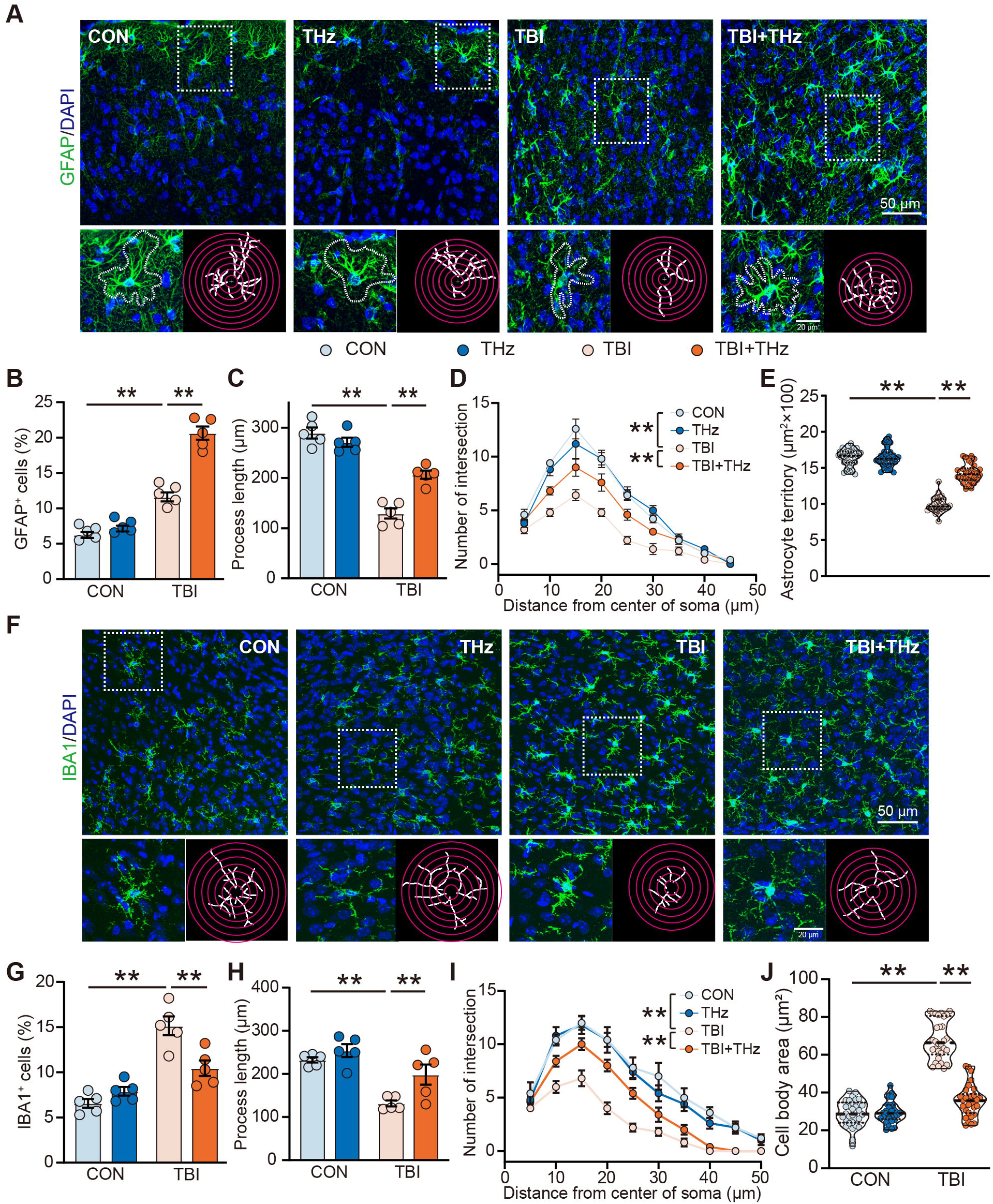
THz wave treatment attenuated TBI-induced glial activation and promoted morphological remodeling. **(A)** Representative immunofluorescence images of astrocytes surrounding the cortical injury site. Dashed boxes indicated the regions shown in the high-magnification insets below. Bottom panels displayed the skeletal reconstruction and concentric circles used for Sholl analysis of astrocyte complexity. Scale bars: 50 µm (top); 20 µm (bottom). (**B**–**E**) Quantitative analysis of astrocytes: percentage of GFAP^+^ cells (B), total process length (C), Sholl analysis of the astrocyte branching complexity (D), and astrocyte territorial area (E). n = 5 mice per group. The data in (E) were derived from 30 cells from 5 mice per group. One-way ANOVA followed by Bonferroni’s post-hoc test was used for panel (B), (C) and (E). Two-way ANOVA followed by Bonferroni’s post-hoc test was used for panel (D). \**P*<0.05, \*\**P*<0.01 (**F**) Representative immunofluorescence images of microglia surrounding the cortical injury site. Dashed boxes indicated the regions shown in the high-magnification insets below. Scale bars: 50 µm (top); 20 µm (bottom). (**G**–**J**) Quantitative analysis of microglia: percentage of IBA1^+^ cells (G), total process length (H), Sholl analysis of microglial branching complexity (I), and microglial cell body area (J). n = 5 mice per group. The data in (J) were derived from 30 cells from 5 mice per group. One-way ANOVA followed by Bonferroni’s post-hoc test was used for panel (G) and (H). Two-way ANOVA followed by Bonferroni’s post-hoc test was used for panel (I). Kruskal-Wallis test followed by Dunn’s post-hoc test was used for panel (J). \*\**P*<0.01.

TBI also increased the number of IBA1^+^ microglia, which decreased by THz wave treatment (Fig. 5F, G). Additionally, TBI induced microglia to adopt an inflammatory state, which was characterized by decreases in the total process length and branch number and an increase in the cell body area, whereas these effects were reversed by THz waves (Fig. 5F, H–J). The expression of the microglial inflammatory genes *Itgam* and *P2ry12* was increased after TBI, but decreased by THz wave treatment as detected 3 h after TBI (Fig. S4B). Changes in the function of glial cells ultimately influence inflammatory responses after TBI. We thus detected the expression of several critical inflammatory factors including *Saa1*, *Tlr1, Il1*β*, Il6,* and *Tnf*α, 12 h and 24 h after TBI. These factors were still highly expressed in the TBI mice but notably decreased in THz wave-treated TBI mice (Fig. S4C).

### THz waves improved BBB integrity and attenuated apoptosis and neurotransmitter dysregulation after TBI

Attenuation of neural inflammation can modify the functions of astrocytes and microglia, which results in improved astrocyte plasticity and promotes maintenance of the BBB. To verify this, we quantified the coverage of astrocytic endfeet on blood vessels. We found that TBI significantly decreased the degree of astrocytic coverage of blood vessels, but THz waves markedly reversed this effect (Fig. 6A, B). The polarity distribution of astrocytic AQP4 is another indicator of BBB integrity. The AQP4 immunofluorescence staining results revealed that THz waves reversed the TBI-induced alteration in AQP4 polarization (Fig. 6C–E).

**Fig. 6.**
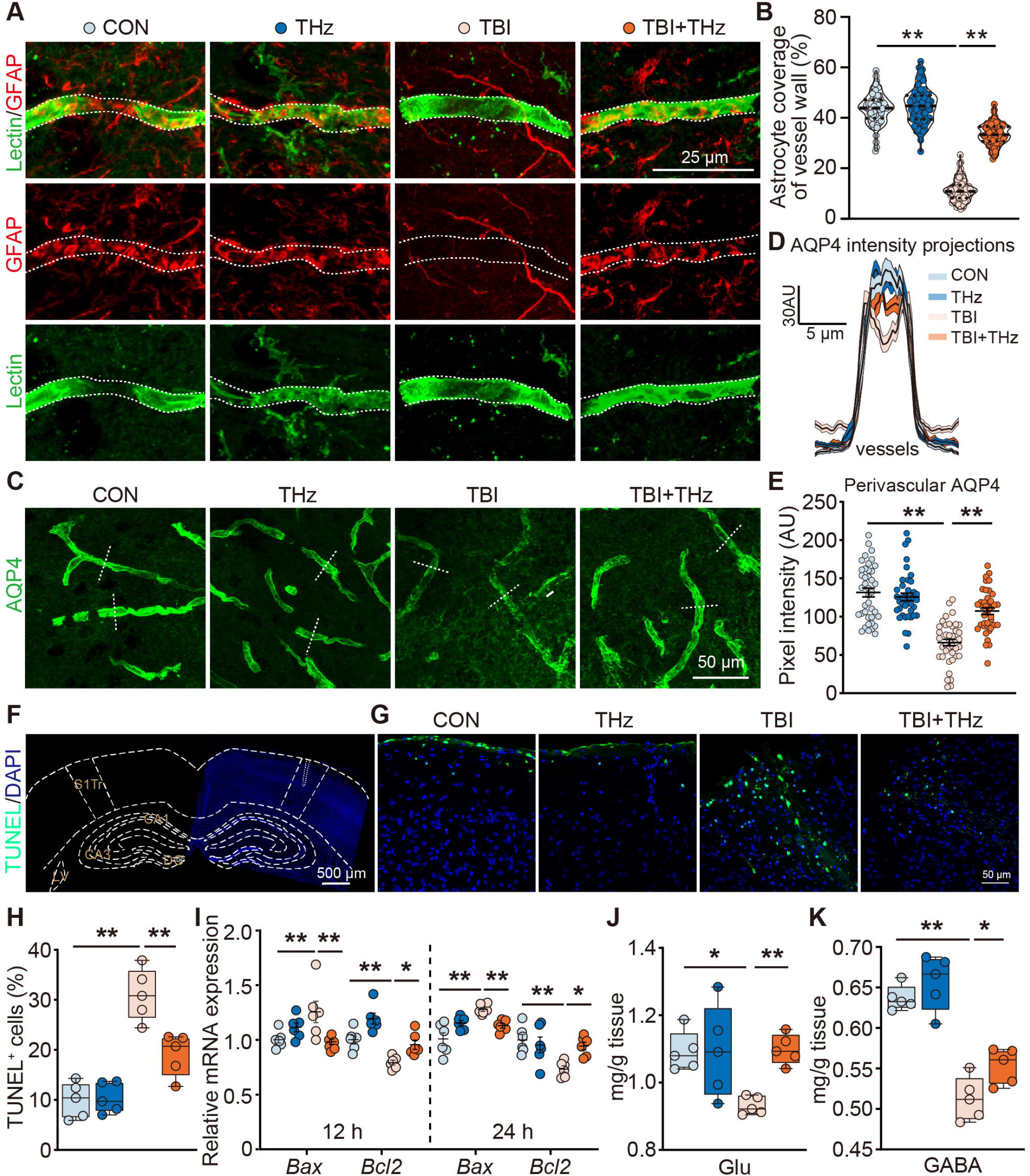
THz wave treatment preserved BBB integrity and attenuated cell death after TBI. **(A)** Representative immunofluorescence images of cortical blood vessels stained for endothelial lectin (green) and astrocyte marker GFAP (red). Dashed lines indicate the vessel outlines used for quantification. Scale bars: 25 µm. **(B)** Quantification of astrocyte endfeet coverage. The data were derived from 90 vessels across 5 mice per group. Kruskal-Wallis test followed by Dunn’s post-hoc test. \*\**P*<0.01. **(C)** Representative images of AQP4 (green) in the peri-lesional cortex. Scale bars: 50 µm. **(D)** Orthogonal fluorescence intensity profiles of AQP4 across blood vessels. Dashed lines in (C) indicate the linear regions of interest used for profiling. **(E)** Quantification of perivascular AQP4 intensity. The data were derived from n = 40 vessels from 5 mice per group. Kruskal-Wallis test followed by Dunn’s post-hoc test. \*\**P*<0.01. (**F**–**H**) Evaluation of cell apoptosis following 24 h of THz wave treatment. (F) Overview showing the injury site. Scale bars: 500 µm. (G, H) High-magnification images (G) and quantification (H) of TUNEL^+^ apoptotic cells (green) co-stained with DAPI (blue). Scale bars: 50 µm. Data are presented as box-and-whisker plots (min to max). n = 5 mice per group. One-way ANOVA with Bonferroni’s post-hoc test. \*\**P*<0.01. (**I**) Relative mRNA expression of *Bax* and *Bcl2* at 12 and 24 h post-THz wave treatment. n = 6 mice per group. One-way ANOVA with Bonferroni’s post-hoc test was used for most genes. Welch’s ANOVA with Tamhane T2 test was used for *Bax* (24 h). \**P*<0.05, \*\**P*<0.01. (**J**, **K**) Levels of Glu (J) and GABA (K) in the peri-lesional cortex tissue lysates. Data are presented as box-and-whisker plots (min to max). n = 5 mice per group. One-way ANOVA with Bonferroni’s post-hoc test. \**P*<0.05, \*\**P*<0.01.

Maintaining BBB integrity is thought to protect cells after injury. We therefore detected changes in cell death using TUNEL staining. We found that THz waves reduced the percentage of TUNEL^+^ cells by 10% in TBI mice (Fig. 6F–H). Consistent with these findings, THz wave treatment effectively counteracted the TBI-induced proapoptotic profile, characterized by the upregulation of *Bax* expression and the downregulation of *Bcl2* expression (Fig. 6I). TBI caused a decrease in the levels of the neurotransmitters glutamate (Glu) and gamma-aminobutyric acid (GABA), potentially reflecting reduced cell survival. Following the restoration of BBB integrity after THz wave treatment, we observed a significant recovery of the levels of both Glu and GABA in TBI mice (Fig. 6J, K).

### THz waves modulated glial cell function by inhibiting PLA2 via resonant coupling

In the stab wound TBI model, primary mechanical disruption of cellular membranes acts as a catalyst for acute secondary injury, triggering a rapid biochemical cascade in which membrane phospholipids are hydrolyzed into potent lipid mediators [38]. To determine whether THz waves mitigated this pathogenic initiator to regulate glial inflammation, we utilized high-performance liquid chromatography (HPLC) to profile the dynamics of free arachidonic acid (ARA) and its main metabolites. TBI provoked robust accumulation of free ARA and its proinflammatory metabolites PGF2α and 8-iso-PGF2α (Fig. 7A, D and F). This was accompanied by depletion of the anti-inflammatory mediators DHA and 13-HODE (Fig. 7K, M). Crucially, THz waves significantly reversed this pathological lipid shift. Because PLA2 serves as the rate-limiting enzyme that liberates ARA from damaged and stressed membranes, we next assessed its functional activity. Consistent with the lipidomic profile, the TBI-induced increase in PLA2 activity was profoundly inhibited by THz wave treatment (Fig. 7N).

**Fig. 7.**
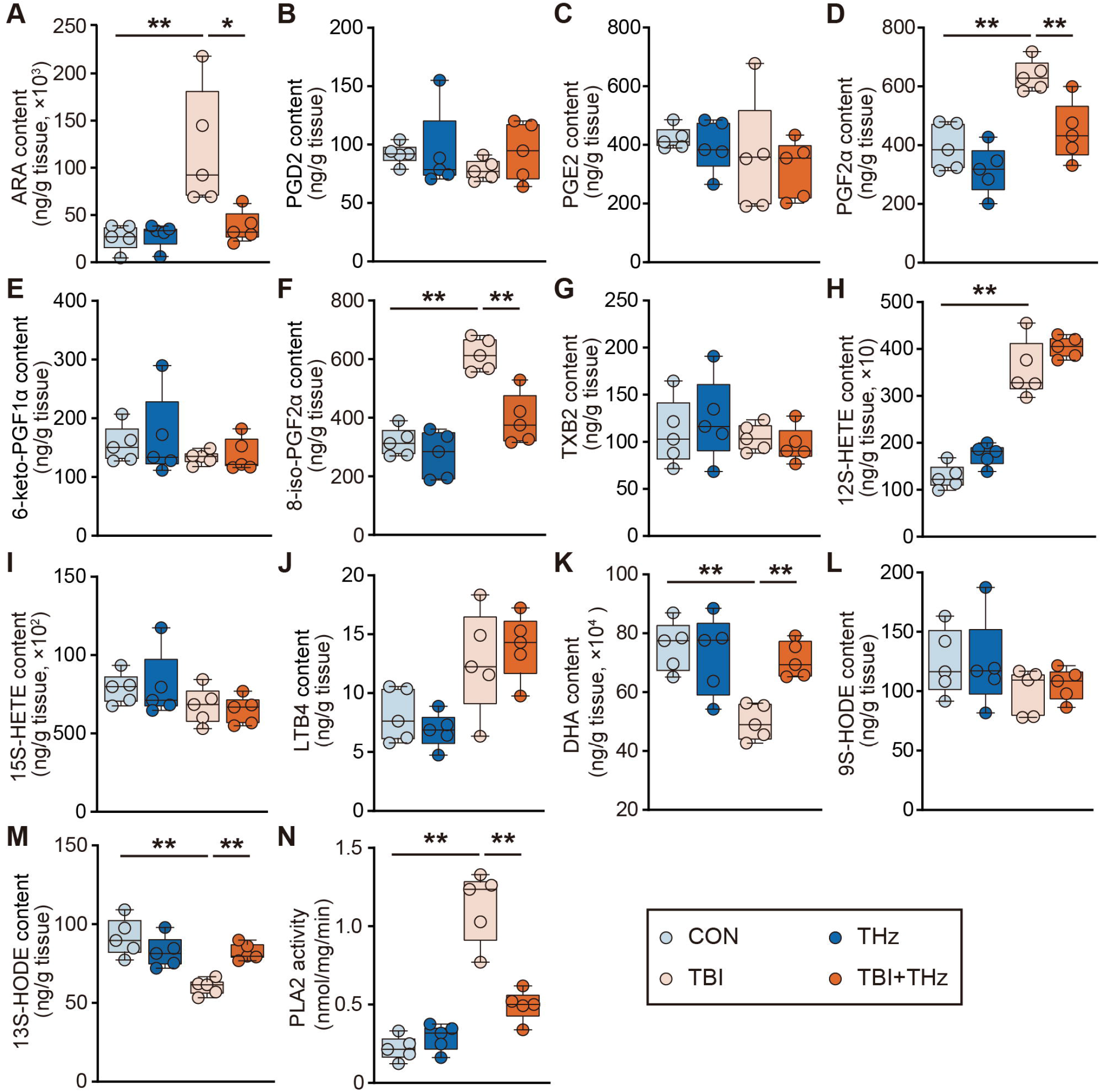
THz wave treatment reversed TBI-induced PLA2 activation and subsequent ARA metabolic cascade. **(A)** Levels of ARA. Kruskal-Wallis test followed by Dunn’s post-hoc test. \**P*<0.05, \*\**P*<0.01. (**B**–**G**) Levels of cyclooxygenase (COX)-derived inflammatory mediators, including PGD2 (B), PGE2 (C), PGF2α (D), 6-keto-PGF1α (E), 8-iso-PGF2α (F), and TXB2 (G). One-way ANOVA with Bonferroni’s post-hoc test. \*\**P*<0.01. (**H**–**J**) Levels of lipoxygenase (LOX)-derived inflammatory mediators: 12S-HETE (H), 15S-HETE (I), and leukotriene B4 (LTB4, J). One-way ANOVA with Bonferroni’s post-hoc test was used for panel (H) and (J). Kruskal-Wallis test followed by Dunn’s post-hoc test was used for panel (I). \*\**P*<0.01. (**K**–**M**) Levels of neuroprotective DHA (K), 9S-HODE (L), and 13S-HODE (M). One-way ANOVA with Bonferroni’s post-hoc test. \*\**P*<0.01. (**N**) Enzymatic activity of PLA2. One-way ANOVA with Bonferroni’s post-hoc test. \*\**P*<0.01. Data are presented as box-and-whisker plots (min to max), with the center line representing the median. n = 5 per group.

We also established an *in vitro* scratch model of cultured mouse astrocytes and microglia, followed by THz wave treatment (Fig. 8A). We first optimized the irradiation parameters by monitoring PLA2 activity. While scratch stimulation significantly increased PLA2 activity in both mouse astrocytes and microglia, THz waves dose-dependently attenuated this increase in enzymatic activity, with the most greatest suppression observed at an intensity of 20 mW/cm² for 30 minutes (Fig. 8B, C); these parameters were thus adopted for subsequent assays. Consistent with the inhibition of PLA2, the intracellular accumulation of its downstream product, ARA, was markedly reduced by THz wave treatment in both glial populations (Fig. 8D, G). Inhibition of the PLA2-ARA axis was translated into significant functional recovery. THz waves effectively reversed the decrease in cell viability induced by scratch injury (Fig. 8E, H) and reduced the transcriptional induction of key proinflammatory cytokines *Il1b*, *Il6*, and *Tnf* (Fig.8F, I). To determine the translational relevance of these findings, we validated the mechanisms in human glial cell models. In both human SVG p12 astrocytes and HMC3 microglia, THz waves significantly reversed the injury-induced increase in PLA2 activity (Fig. 8J, L) and reduced the expression of the proinflammatory genes *IL1B*, *IL6* and *TNF* (Fig. 8K, M). Collectively, these data identify the PLA2-ARA metabolic axis as a conserved molecular pathway involved in the anti-inflammatory effects of THz waves in glial cells.

**Fig. 8.**
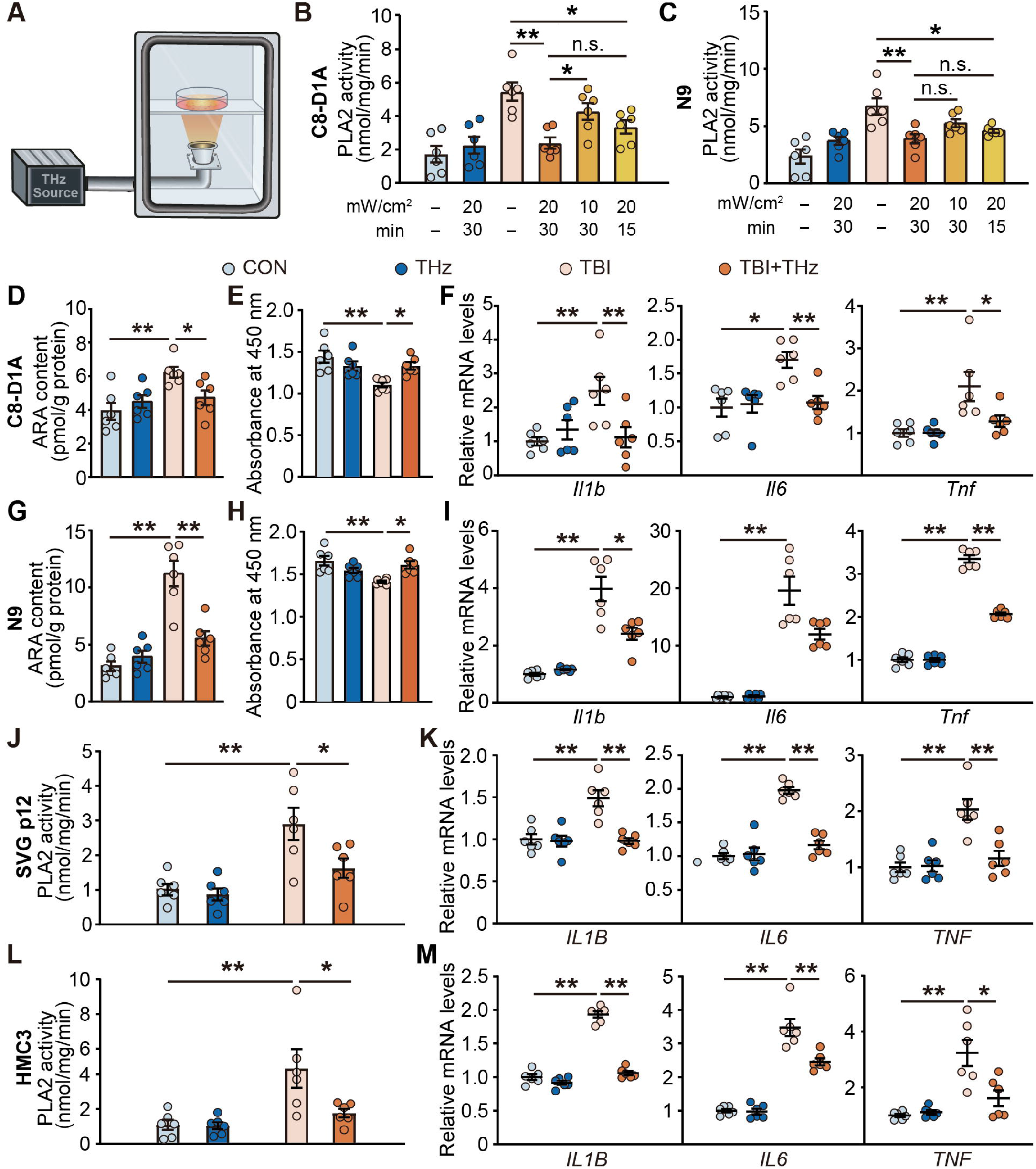
THz wave treatment ameliorated TBI-induced neuroinflammation and rescued glial cell viability via the PLA2-ARA pathway. **(A)** Schematic illustration of the *in vitro* THz wave treatment setup for cultured glial cells. (**B**, **C**) Optimization of THz wave parameters (intensity and duration) on PLA2 activity in C8-D1A astrocytes (B) and N9 microglia (C). n = 6. One-way ANOVA with Bonferroni’s post-hoc test. \**P*<0.05, \*\**P*<0.01. (**D**–**F**) Assessment of ARA content (D), cell viability measured by CCK-8 assay (E), and relative mRNA expression of proinflammatory cytokines (F) in C8-D1A cells. n = 6. One-way ANOVA with Bonferroni’s post-hoc test was used for panel (D) and (E), as well as for *Il1b and Tnf* in panel (F). Kruskal-Wallis test followed by Dunn’s post-hoc test was used for *Il6* in panel (F). \**P*<0.05, \*\**P*<0.01. (**G**–**I**) Assessment of ARA content (G), cell viability (H), and relative mRNA expression of proinflammatory cytokine (I) in N9 microglia. n = 6. One-way ANOVA with Bonferroni’s post-hoc test was used for panel (G). Welch’s ANOVA with Tamhane T2 test was used for panel (H) and for *Il1b* and *Tnf* in panel (I). Kruskal-Wallis test followed by Dunn’s post-hoc test was used for *Il6* in panel (I). \**P*<0.05, \*\**P*<0.01. (**J**–**M**) Validation of THz wave effects in human glial cell lines: PLA2 activity and proinflammatory cytokine expression in SVG p12 astrocytes (J, K) and HMC3 microglia (L, M). n = 6. One-way ANOVA with Bonferroni’s post-hoc test was used for panel (J–L) and for *IL1B* and *IL6* in panel (M). Welch’s ANOVA with Tamhane T2 test was used for *TNF* in panel (M). \**P*<0.05, \*\**P*<0.01.

To elucidate the molecular basis of the observed anti-inflammatory effects, we performed MD simulations and quantum chemical calculations on the PLA2–substrate complex (Fig. 9A). Spectral analysis within the 0–5 THz window revealed a distinct absorption “fingerprint” for PLA2 at 0.22 THz (Fig. 9B). Crucially, water molecules exhibited minimal absorption at this frequency, creating a transparency window that facilitated direct energy coupling to the PLA2 protein. Quantum simulations of the chemical dynamics of the catalytic pocket identified the arginine (Arg) residue as the primary resonator at 0.22 THz, which exhibited a prominent vibration peak distinct from that of other residues such as glutamate (Fig. 9C, D). This suggested that 0.22 THz waves selectively targeted the non-covalent interactions mediated by Arg residues.

**Fig. 9.**
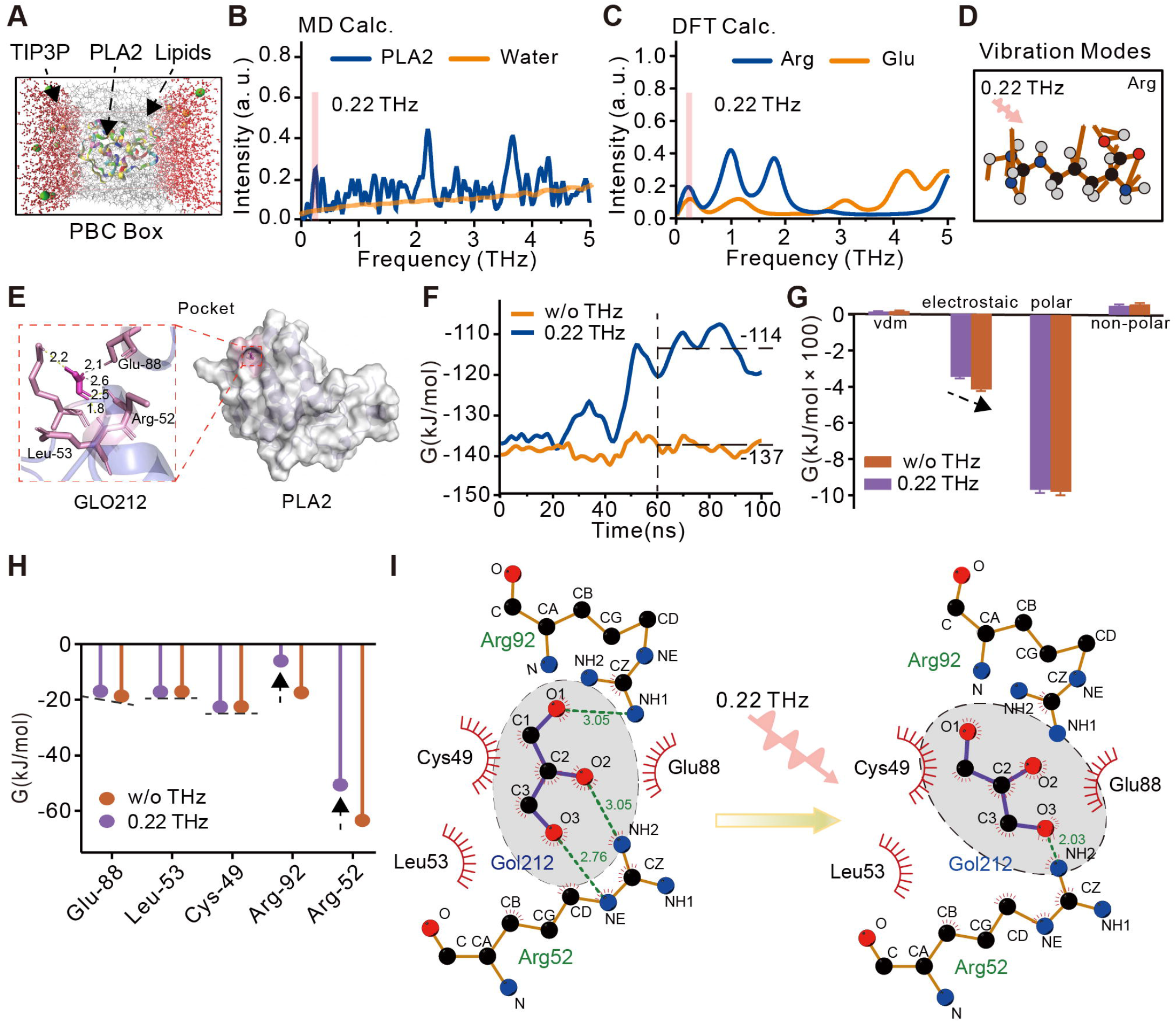
THz waves destabilized the PLA2-substrate binding via arginine-mediated resonance. **(A)** MD simulation system of the PLA2-substract complex in a solvated water box. **(B)** Absorption spectra of PLA2 and water, highlighting a characteristic spectral “fingerprint” of PLA2 at 0.22 THz. **(C)** Vibrational spectra of the binding pocket residues. **(D)** Arg was the primary resonator at 0.22 THz, characterized by collective low-frequency modes. **(E)** Schematic of the PLA2 structure under the applied THz electric field (0.5 V/nm). **(F)** Time-evolution of the binding free energy (G) between PLA2 and the substrate, which showed significant destabilization under 0.22 THz waves compared to non-irradiated controls (w/o THz). **(G)** Energy decomposition analysis revealing reduced electrostatic interactions under 0.22 THz waves. (H) Residue-specific energy analysis identified that Arg52 and Arg92 were the primary contributors to the reduced binding affinity (ΔG > 10 kJ/mol). Data are presented as mean ± s.d. (n = 4 independent simulations). **(I)** 2D interaction diagrams illustrating the binding site before and after THz wave treatment. Changes in the binding interface are highlighted within the grey shaded circles, where THz waves selectively disrupt critical hydrogen bonds between Arg52/Arg92 and the substrate.

We next assessed how this resonant coupling influences substrate binding dynamics. While the PLA2–substrate complex remained stable under control conditions, the application of 0.5 V/nm 0.22 THz waves triggered significant destabilization. Specifically, the binding free energy increased by nearly 23 kJ/mol, indicating a substantial reduction in the predicted binding affinity (Fig. 9E, F). Energy decomposition analysis revealed that this destabilization was driven primarily by electrostatic perturbations (Fig. 9G). Residue-specific profiling identified Arg52 and Arg92, key residues for substrate anchoring, as the primary loci of this disruption, as evidenced by the largest loss in interaction energy (Fig. 9H). Visualization of the structure confirmed that 0.22 THz waves specifically disrupt the hydrogen bonding network linking Arg52 and Arg92 to the substrate while leaving the hydrophobic contacts (e.g., with Leu53 and Cys49) largely intact (Fig. 9I). Collectively, these data suggest that 0.22 THz waves physically impair PLA2 catalytic efficiency by disrupting the critical hydrogen bonding network within the binding pocket, thereby inhibiting the release of ARA and its downstream inflammatory cascade.

## Discussion

The unique effects of THz waves on biomolecules hold great promise for their potential in treating brain diseases. However, the detailed effects and mechanisms of THz waves on brain tissues remain incompletely understood. Our findings revealed that THz wave treatment specifically reduced PLA2 activity, which decreased ARA production. These molecular changes promoted a shift in glial cells from a proinflammatory state to a neuroprotective state, and attenuated neuroinflammation after TBI. These THz-induced effects help reduce cell death and promote functional recovery following TBI. Our findings provide novel evidence for the application of THz waves in the treatment of brain diseases.

As a noninvasive physical therapy modality, THz waves have attracted significant attention because of their potential in treating spinal injuries, Alzheimer’s Disease (AD), and other diseases. The unique advantages of THz biotechnology, such as noninvasive, convenience, and rapid efficacy, make it highly promising for brain disease therapy [20,27,39]. However, the application of THz waves is currently restricted by several factors. The primary restriction is that our understanding of the detailed effects and mechanisms of THz waves on brain tissues remains incomplete. One of the most compelling features of THz waves is their potential to rapidly modulate cell functions by influencing the activity of specific receptors and enzymes. These findings hold great promise for treating brain diseases by modulating the functions of glial cells, which play a critical role in the progression of neuroinflammation.

One major finding of this study was that we identified previously unknown aspects of how THz waves affect glial cells. The functions of both astrocytes and microglia were modified by THz wave treatment after TBI, which fundamentally attenuated neuroinflammatory responses. We observed not only a reduction in the expression of reactive glial cell markers following THz wave treatment, but also an increase in their morphological plasticity. These findings suggest that THz wave treatment has multifaceted beneficial effects on the modulation of glial cell function after TBI. As a result, both cell death and neurobehavioral deficits were ameliorated.

Previous studies have indicated that THz waves can modulate neuroinflammation by regulating glial cell activity. Treatment with 0.14 THz attenuated the inflammatory response after spinal cord injury and promoted functional recovery in a mouse model [28]. THz wave treatment has also been shown to reduce reactive astrocyte and microglia populations while modulating neuroinflammation in the cerebral cortex and hippocampus of AD mice [27]. THz waves have also been shown to suppress oligodendrocyte precursor cell proliferation while promoting differentiation in cultured cell models [16]. Additionally, THz waves have been demonstrated to modulate immune responses in peripheral tissues, such as the skin. In a collagen-induced arthritis mouse model, 0.1 THz waves significantly reduced proinflammatory cytokine levels in both local skin tissue and serum [40]. These findings suggest that THz waves exhibit significant potential in modulating glial cell activity and neuroimmune responses, although the underlying mechanisms remain incompletely understood.

Here, the detailed alterations in glial cell functions were mostly revealed by changes in the transcriptional profiles detected by bulk RNA-seq and snRNA-seq analyses. Specifically, the RNA-seq data revealed that THz wave treatment robustly mitigated TBI-induced transcriptional dysregulation, rescuing key gene networks governing glial responses and tissue repair. In particular, this restoration of the transcriptome extended beyond glia to neurons, highlighting broad neuroprotective effects across diverse cell lineages. Furthermore, although the snRNA-seq gene markers showed only marginal shifts in relative cell proportions, these early transcriptional changes were associated with the changes in glial cell populations, as revealed by the later immunofluorescence results. Because snRNA-seq profiling was performed acutely at 6 h post-irradiation, it captured the sweeping transcriptional reprogramming that occurred before the onset of slower population-level dynamics, such as proliferation and apoptosis. Thus, this early transcriptomic reprogramming preceded and ultimately drove the overt histological alterations observed at later time points.

The inhibition of proinflammatory gene expression in astrocytes and microglia during the early stages following TBI plays a critical role in regulating glial cell functions. Many of these genes, such as *Saa1*, *Saa3*, *Tlr1*, *Il1*β, *Il6, Serpina3n*, *Hbegf and Gfap*, are key mediators involved in modulating microglial and astrocyte functions and cell–cell interactions [41–45]. Modification of these factors could shift glial cell phenotypes from proinflammatory to anti-inflammatory states [44,46,47]. These changes help limit the overactivation of astrocytes and microglia, thereby restraining excessive inflammatory responses after TBI, as evidenced by decreased expression of inflammatory markers at 24 h post-injury. Furthermore, such alterations might prevent excessive astrogliosis, which can impede a major barrier to neural regeneration following TBI.

Maintaining the morphological plasticity of glial cells is also critically important for minimizing tissue damage and promoting neural regeneration following TBI, particularly with respect to the process plasticity of astrocytes [48–50]. Astrocytes play essential roles in preserving the integrity of the BBB and supporting neuronal function. We found that THz wave treatment restored the integrity of the BBB destroyed by TBI. This restoration contributed to the reduced expression of proinflammatory factors and decreased cell death post-injury. Collectively, these THz-induced changes in glial cell functions appeared to support neural regeneration after TBI, as evidenced by improved neurological behavioral outcomes at both 24 h and 7 days post-injury. These findings support the application of THz technology for TBI treatment.

How THz waves influence cell function remains largely unknown. The characteristics of THz waves may enable them to induce conformational changes in key enzymes that are crucial for immune responses or their interactions with substrates. For instance, THz waves have specific effects on hydrogen, carbonyl bonds, and carboxyl bonds, which are known to play critical roles in the variety of conformational changes in many neurotransmitters and the interactions between ligands and receptors [51–53]. Here, we report that THz waves physically inhibit PLA2 activity by disrupting the critical hydrogen-bonding network within the binding pocket. This finding contributes to elucidating the detailed molecular mechanisms by which THz waves modulate glial cell functions, demonstrating that THz wave treatment inhibits PLA2 activity via resonant coupling.

PLA2 is a critical enzyme that cleaves and releases active ARA from the cell membrane, playing a crucial role in initiating inflammatory responses. [54,55]. The functions of glial cells might also be directly regulated by PLA2. Additionally, changes in PLA2 activity play key roles in regulating the expression of proinflammatory factors. These factors help regulate the functions of astrocytes and microglia. Our findings indicated that the regulation of PLA2 activity may be one of the key mechanisms through which THz waves modulate glial cell functions and inflammatory process. Our data also highlight the complex interplay of molecular signals influenced by THz waves. Furthermore, we found that PLA2 activity was strongly inhibited in the injured mouse brain, cultured mouse astrocytes, microglia, and human glial cells after THz wave treatment. The results indicated that the beneficial effects of THz waves detected in mice might also be applied in humans.

A challenge that hinders the studies of the biological effects of THz waves is the difficulty in generating a stable and uniform THz field. In this study, we generated a stable and uniform THz field in a specific area of the brain that covered the entire injury sites, which was crucial for research progression. Given that the frequency of THz waves approaches the optical regime, the energy distribution of the majority of previously employed THz fields tends to follow a gamma curve [56]. This phenomenon has been observed particularly in studies using optical fiber. This non-uniform distribution resulted in excessively high energy at the center and very low energy at the edges. As a result, accurately determining the true power density exerted on biological tissues becomes a great challenge. Additionally, this uneven energy distribution may account for the inconsistent results observed in previous studies.

The energy variation within the central area was maintained at no more than 2.16% in our study, ensuring that the majority of the exposed brain region received a uniform power density. Based on the observed thermal increasing curves, this energy level did not cause significant thermal effects in the brain tissue. Although previous studies have shown that THz wave treatment can suppress cell proliferation and trigger oxidative stress in cultured cells, these effects may be due to primarily high power associated thermal effects [16,57–59]. Currently, there is insufficient evidence to determine the threshold for THz-induced damage *in vivo*. Considering the significant attenuation of THz waves in biological tissues, it is likely that the *in vivo* threshold is higher than that observed *in vitro*. Consequently, the power density utilized in our investigation was likely to be safe and without side effects, as demonstrated by the cell viability results *in vitro*.

Additionally, THz wave treatment influences neuronal activity and leads to changes in behavior. Specific waves at a frequency of 53.6 THz have been shown to regulate Na^+^/K^+^ channel activation and improve cognitive function [26,60,61]. Na^+^, K^+^-ATPase energy consumption was also found to communicate with THz unipolar stimulation between 0.1 and 1.2 THz [62]. Although we did not directly detect changes in neuronal activity in our study, this does not imply that THz waves had no effect on neuronal activity in our experimental model. Notably, our snRNA-seq data revealed that THz wave treatment promoted the transcriptional recovery of genes related in injury repair in both excitatory neurons and interneurons following TBI, suggesting potential molecular mechanisms underlying neuronal resilience. This topic merits further investigation. Here, our research revealed that the beneficial effects on behavior recovery lasted for 7 days after THz wave treatment. These findings suggest that THz waves induced long-term functional changes in brain cells beyond transitory changes in neuronal activity. In this case, the effects of THz waves on altered glial cell function observed in our study provide a much stronger explanation for the long-term benefits on cell death reduction and behavior recovery.

In summary, our findings provide robust evidence that THz wave treatment modulates glial cell functions by inhibiting PLA2 activity following TBI. Nevertheless, further investigations are needed to fully characterize the underlying mechanisms, refine treatment protocols, and evaluate the long-term safety and efficacy of this intervention. If these therapeutic effects are confirmed, THz wave therapy might represent a promising noninvasive approach for the management of TBI, with the potential to significantly improve outcomes and quality of life for individuals living with the chronic sequelae of brain trauma.

## Abbreviations

AD: Alzheimer’s disease
ANOVA: Analysis of variance
AP: Anteroposterior
AQP4: Aquaporin-4
ARA: Arachidonic acid
Arg: Arginine
BPs: Biological processes
BBB: Blood–brain barrier
BBT: Beam balance test
CCK-8: Cell counting kit-8
DAMPs: Damage-associated molecular patterns
DEGs: Differentially expressed genes
DV: Dorsoventral
ELISA: Enzyme-linked immunosorbent assay
EMP: Elevated plus maze
FWG-TWT: Folded-waveguide traveling-wave tube
GABA: Gamma-aminobutyric acid
Glu: Glutamate
GO: Gene ontology
HPLC: High-performance liquid chromatography
IQRs: Interquartile ranges
KEGG: Kyoto encyclopedia of genes and genomes
LEL: Lycopersicon esculentum lectin
MD: Molecular dynamics
ML: Mediolateral
OFT: Open field test
PFA: Paraformaldehyde
PLA2: Phospholipase A2
PRF: Pulse repetition frequency
qRT-PCR: Quantitative real-time PCR
ROI: Regions of interest
snRNA-seq: Single-nucleus RNA-sequencing
TBI: Traumatic brain injury
THz: Terahertz
TST: Tail suspension test
TUNEL: Terminal deoxynucleotidyl transferase dUTP nick end labeling
UMAP: Uniform manifold approximation and projection

## Supplementary Information

Fig. S1 Representative locomotor traces of the open field test and elevated plus maze tests 7 days after THz wave treatment.

Fig. S2 Global transcriptomic profiling and overlap analysis of TBI mice after THz wave treatment.

Fig. S3 Transcriptional remodeling of interneurons by THz wave treatment.

Fig. S4 THz wave treatment modulated gene expression related to glial activation and inflammatory following TBI.

Supplementary Table 1 Primer sequences for real-time PCR analyses.

## Acknowledgments

We would like to thank Liting Wang who helped with confocal image acquisitions.

## Author contributions

Conceived and designed experiments: C.C. and H.P. Performed the experiments: Q.M., K.W., Z.H., M.L., C.Y., Y.Z., S.L., R.S., M.H., K.Z., P.G., P.D. Analyzed the data: Q.M., J.Z., C.C. Wrote the manuscript: C.C. Revised the article: H.P., L.Z., Z.Y. All authors approved the final version of the manuscript.

## Data availability

Bulk RNA sequencing raw data are available in the Genome Sequence Archive (GRA) under the accession number CRA050512. snRNA-seq raw data are available in the Sequence Read Archive (SRA) under the accession number PRJNA1532086. The source data behind the graphs in the paper are available upon reasonable request.

## Declarations

### Ethics approval

The animal handling and experimental manipulations were approved by the Animal Specialty Committee of the Army Medical University (AMUWEC20210385).

## References

1. Roth TL, Nayak D, Atanasijevic T, Koretsky AP, Latour LL, McGavern DB. Transcranial amelioration of inflammation and cell death after brain injury. Nature. 2014;505:223–8. 10.1038/nature12808

2. Simon DW, McGeachy MJ, Bayır H, Clark RSB, Loane DJ, Kochanek PM. The far-reaching scope of neuroinflammation after traumatic brain injury. Nat Rev Neurol. 2017;13:171–91. 10.1038/nrneurol.2017.13

3. Jassam YN, Izzy S, Whalen M, McGavern DB, El Khoury J. Neuroimmunology of Traumatic Brain Injury: Time for a Paradigm Shift. Neuron. 2017;95:1246–65. 10.1016/j.neuron.2017.07.010

4. Corps KN, Roth TL, McGavern DB. Inflammation and neuroprotection in traumatic brain injury. JAMA Neurol. 2015;72:355–62. 10.1001/jamaneurol.2014.3558

5. Salehpour F, Mahmoudi J, Kamari F, Sadigh-Eteghad S, Rasta SH, Hamblin MR. Brain Photobiomodulation Therapy: a Narrative Review. Mol Neurobiol. 2018;55:6601–36. 10.1007/s12035-017-0852-4

6. Pu Z, Wu Y, Zhu Z, Zhao H, Cui D. A new horizon for neuroscience: terahertz biotechnology in brain research. Neural Regen Res. 2025;20:309–25. 10.4103/NRR.NRR-D-23-00872

7. Yang X, Zhao X, Yang K, Liu Y, Liu Y, Fu W, et al. Biomedical Applications of Terahertz Spectroscopy and Imaging. Trends Biotechnol. 2016;34:810–24. 10.1016/j.tibtech.2016.04.008

8. Banks PA, Kleist EM, Ruggiero MT. Investigating the function and design of molecular materials through terahertz vibrational spectroscopy. Nat Rev Chem. 2023;7:480–95. 10.1038/s41570-023-00487-w

9. Damari R, Weinberg O, Krotkov D, Demina N, Akulov K, Golombek A, et al. Strong coupling of collective intermolecular vibrations in organic materials at terahertz frequencies. Nat Commun. 2019;10:3248. 10.1038/s41467-019-11130-y

10. Balos V, Kaliannan NK, Elgabarty H, Wolf M, Kühne TD, Sajadi M. Time-resolved terahertz-Raman spectroscopy reveals that cations and anions distinctly modify intermolecular interactions of water. Nat Chem. 2022;14:1031–7. 10.1038/s41557-022-00977-2

11. Lou J, Jiao Y, Yang R, Huang Y, Xu X, Zhang L, et al. Calibration-free, high-precision, and robust terahertz ultrafast metasurfaces for monitoring gastric cancers. Proc Natl Acad Sci U S A. 2022;119:e2209218119. 10.1073/pnas.2209218119

12. Stantchev RI, Yu X, Blu T, Pickwell-MacPherson E. Real-time terahertz imaging with a single-pixel detector. Nat Commun. 2020;11:2535. 10.1038/s41467-020-16370-x

13. Shi J, Yoo D, Vidal-Codina F, Baik C-W, Cho K-S, Nguyen N-C, et al. A room-temperature polarization-sensitive CMOS terahertz camera based on quantum-dot-enhanced terahertz-to-visible photon upconversion. Nat Nanotechnol. 2022;17:1288–93. 10.1038/s41565-022-01243-9

14. Shi S, Yuan S, Zhou J, Jiang P. Terahertz technology and its applications in head and neck diseases. iScience. 2023;26:107060. 10.1016/j.isci.2023.107060

15. Zhang J, Li S, Le W. Advances of terahertz technology in neuroscience: Current status and a future perspective. iScience. 2021;24:103548. 10.1016/j.isci.2021.103548

16. Zhao X, Zhang M, Liu Y, Liu H, Ren K, Xue Q, et al. Terahertz exposure enhances neuronal synaptic transmission and oligodendrocyte differentiation in vitro. iScience. 2021;24:103485. 10.1016/j.isci.2021.103485

17. Liu L, Li T, Liu Z, Fan F, Yuan H, Zhang Z, et al. Terahertz polarization sensing based on metasurface microsensor display anti-proliferation of tumor cells with aspirin. Biomed Opt Express. 2020;11:2416–30. 10.1364/BOE.392056

18. Abufadda MH, Erdélyi A, Pollák E, Nugraha PS, Hebling J, Fülöp JA, et al. Terahertz pulses induce segment renewal via cell proliferation and differentiation overriding the endogenous regeneration program of the earthworm Eisenia andrei. Biomed Opt Express. 2021;12:1947–61. 10.1364/BOE.416158

19. Zhong Y, Yu Y, Li Y, Yin J, Sun Y, Jiang R, et al. Terahertz photons promote neuron growth and synapse formation through cAMP signaling pathway. PhotoniX. 2025;6:9. 10.1186/s43074-025-00165-8

20. Yu Y, Wu K, Yang X, Long J, Chang C. Terahertz Photons Improve Cognitive Functions in Posttraumatic Stress Disorder. Research (Wash D C). Washington, D.C.; 2023;6:0278. 10.34133/research.0278

21. Shaoqing M, Zhiwei L, Shixiang G, Chengbiao L, Xiaoli L, Yingwei L. The laws and effects of terahertz wave interactions with neurons. Front Bioeng Biotechnol. 2023;11:1147684. 10.3389/fbioe.2023.1147684

22. Tan X, Gao M, Chang C. A new means of energy supply driven by terahertz photons recovers related neural activity. iScience. 2023;26:105979. 10.1016/j.isci.2023.105979

23. Tan SZ, Tan PC, Luo LQ, Chi YL, Yang ZL, Zhao XL, et al. Exposure Effects of Terahertz Waves on Primary Neurons and Neuron-like Cells Under Nonthermal Conditions. Biomed Environ Sci. 2019;32:739–54. 10.3967/bes2019.094

24. Kim K-T, Park J, Jo SJ, Jung S, Kwon OS, Gallerano GP, et al. High-power femtosecond-terahertz pulse induces a wound response in mouse skin. Sci Rep. 2013;3:2296. 10.1038/srep02296

25. Jaber A, Reitz M, Singh A, Maleki A, Xin Y, Sullivan BT, et al. Hybrid architectures for terahertz molecular polaritonics. Nat Commun. 2024;15:4427. 10.1038/s41467-024-48764-6

26. Zhang J, He Y, Liang S, Liao X, Li T, Qiao Z, et al. Non-invasive, opsin-free mid-infrared modulation activates cortical neurons and accelerates associative learning. Nat Commun. 2021;12:2730. 10.1038/s41467-021-23025-y

27. Zhang J, Chen Y, Zhao Y, Wang P, Ding H, Liu C, et al. Terahertz Irradiation Improves Cognitive Impairments and Attenuates Alzheimer’s Neuropathology in the APPSWE/PS1DE9 Mouse: A Novel Therapeutic Intervention for Alzheimer’s Disease. Neurosci Bull. 2024;40:857–71. 10.1007/s12264-023-01145-3

28. Xu D, Liu R, Li B, Zhang H, Yang Y. Effect and mechanism of terahertz irradiation in repairing spinal cord injury in mice. Gene. 2023;860:147218. 10.1016/j.gene.2023.147218

29. Chen J, Zhang C, Jiang H, Li Y, Zhang L, Robin A, et al. Atorvastatin induction of VEGF and BDNF promotes brain plasticity after stroke in mice. J Cereb Blood Flow Metab. 2005;25:281–90. 10.1038/sj.jcbfm.9600034

30. Livak KJ, Schmittgen TD. Analysis of relative gene expression data using real-time quantitative PCR and the 2(-Delta Delta C(T)) Method. Methods. San Diego, Calif.; 2001;25:402–8. 10.1006/meth.2001.1262

31. Abraham MJ, Murtola T, Schulz R, Páll S, Smith JC, Hess B, et al. GROMACS: High performance molecular simulations through multi-level parallelism from laptops to supercomputers. SoftwareX. 2015;1–2:19–25. 10.1016/j.softx.2015.06.001

32. Khan SA, Ilies MA. The Phospholipase A2 Superfamily: Structure, Isozymes, Catalysis, Physiologic and Pathologic Roles. Int J Mol Sci. 2023;24:1353. 10.3390/ijms24021353

33. Heyden M, Sun J, Funkner S, Mathias G, Forbert H, Havenith M, et al. Dissecting the THz spectrum of liquid water from first principles via correlations in time and space. Proc Natl Acad Sci U S A. 2010;107:12068–73. 10.1073/pnas.0914885107

34. Genheden S, Ryde U. The MM/PBSA and MM/GBSA methods to estimate ligand-binding affinities. Expert Opin Drug Discov. 2015;10:449–61. 10.1517/17460441.2015.1032936

35. Wang Y, Xu Y, Liu Y, Lin J, Hong X, Yan S. Pirin knockdown alleviates the progression of metabolic dysfunction-associated steatotic liver disease by inhibiting hepatic lipid deposition, inflammation, and fibrosis. Mol Cell Endocrinol. 2025;608:112632. 10.1016/j.mce.2025.112632

36. Law RHP, Zhang Q, McGowan S, Buckle AM, Silverman GA, Wong W, et al. An overview of the serpin superfamily. Genome Biol. 2006;7:216. 10.1186/gb-2006-7-5-216

37. Lee J-S, Hsu Y-H, Chiu Y-S, Jou I-M, Chang M-S. Anti-IL-20 antibody improved motor function and reduced glial scar formation after traumatic spinal cord injury in rats. J Neuroinflammation. 2020;17:156. 10.1186/s12974-020-01814-4

38. Chao H, Anthonymuthu TS, Kenny EM, Amoscato AA, Cole LK, Hatch GM, et al. Disentangling oxidation/hydrolysis reactions of brain mitochondrial cardiolipins in pathogenesis of traumatic injury. JCI Insight. 2018;3:e97677, 97677. 10.1172/jci.insight.97677

39. Wang P, Tan C, Peng W, Yan Z, Jiang W, Zhao H, et al. Transcranial High-Frequency Terahertz Stimulation Alleviates Anxiety-like Behavior in Mice via a Noninvasive Approach. Research (Wash D C). Washington, D.C.; 2025;8:0766. 10.34133/research.0766

40. Zhang Q, Shang S, Li X, Lu X. Anti-Inflammatory and Immunomodulatory Effects of 0.1 Sub-Terahertz Irradiation in Collagen-Induced Arthritis Mice. Int J Mol Sci. 2024;25:5963. 10.3390/ijms25115963

41. Yu J, Zhu H, Taheri S, Mondy W, Bonilha L, Magwood GS, et al. Serum Amyloid A-Mediated Inflammasome Activation of Microglial Cells in Cerebral Ischemia. J Neurosci. 2019;39:9465–76. 10.1523/JNEUROSCI.0801-19.2019

42. Koupourtidou C, Schwarz V, Aliee H, Frerich S, Fischer-Sternjak J, Bocchi R, et al. Shared inflammatory glial cell signature after stab wound injury, revealed by spatial, temporal, and cell-type-specific profiling of the murine cerebral cortex. Nat Commun. 2024;15:2866. 10.1038/s41467-024-46625-w

43. Bai Y, Choi HB, Wendt S, Towriss M, Lin AJ, Groten CJ, et al. A Microglia-Astrocyte Signaling Axis Regulates Astrocyte Piezo1 Expression and Inflammatory Responses. Glia. 2026;74:e70199. 10.1002/glia.70199

44. Linnerbauer M, Lößlein L, Vandrey O, Peter A, Han Y, Tsaktanis T, et al. The astrocyte-produced growth factor HB-EGF limits autoimmune CNS pathology. Nat Immunol. 2024;25:432–47. 10.1038/s41590-024-01756-6

45. Leng K, Rose IVL, Kim H, Xia W, Romero-Fernandez W, Rooney B, et al. CRISPRi screens in human iPSC-derived astrocytes elucidate regulators of distinct inflammatory reactive states. Nat Neurosci. 2022;25:1528–42. 10.1038/s41593-022-01180-9

46. Li Q, Huang Y, Ban T, Chen K, Zhen X, Dai Q, et al. Serum amyloid A drive microglia shift to a resolving phenotype through Nrf2. Neuropharmacology. 2025;270:110374. 10.1016/j.neuropharm.2025.110374

47. Willis EF, MacDonald KPA, Nguyen QH, Garrido AL, Gillespie ER, Harley SBR, et al. Repopulating Microglia Promote Brain Repair in an IL-6-Dependent Manner. Cell. 2020;180:833–846.e16. 10.1016/j.cell.2020.02.013

48. Hein TM, Nespoli E, Hakani M, Wendt H, May SN, Jorzik J, et al. NF-κB activation in astrocytes impairs wound healing after traumatic brain injury in male mice. Nat Commun. 2026;17:2323. 10.1038/s41467-026-70304-7

49. Cieri MB, Villarreal A, Gomez-Cuautle DD, Mailing I, Ramos AJ. Progression of reactive gliosis and astroglial phenotypic changes following stab wound-induced traumatic brain injury in mice. J Neurochem. 2023;167:183–203. 10.1111/jnc.15941

50. Ni H, Zhou Z, Estill M, Halawani D, Junqueira Alves C, Shen L, et al. Plexin-B1 safeguards astrocyte agility and glial alignment to facilitate wound corralling and axon pathfinding in mouse spinal cord injury model. Nat Commun. 2025;16:10098. 10.1038/s41467-025-65095-2

51. Zhu Z, Wu Y, Wang J, Ji T, Qin W, Zhu Z, et al. Terahertz wave targeting modulates the dedocking of neurotransmitters with receptors. Fundam Res. 2025;5:586–92. 10.1016/j.fmre.2024.12.001

52. Song Z, Sun Y, Liu P, Ruan H, He Y, Yin J, et al. Terahertz Wave Alleviates Comorbidity Anxiety in Pain by Reducing the Binding Capacity of Nanostructured Glutamate Molecules to GluA2. Research (Wash D C). Washington, D.C.; 2024;7:0535. 10.34133/research.0535

53. Shen J, Zhu Z, Zhang Z, Guo C, Zhang J, Ren G, et al. Ultra-broadband terahertz fingerprint spectrum of melatonin with vibrational mode analysis. Spectrochim Acta A Mol Biomol Spectrosc. 2021;247:119141. 10.1016/j.saa.2020.119141

54. Zhang H-J, Chen Y-T, Hu X-L, Cai W-T, Wang X-Y, Ni W-F, et al. Functions and mechanisms of cytosolic phospholipase A2 in central nervous system trauma. Neural Regen Res. 2023;18:258–66. 10.4103/1673-5374.346460

55. Wang B, Wu L, Chen J, Dong L, Chen C, Wen Z, et al. Metabolism pathways of arachidonic acids: mechanisms and potential therapeutic targets. Signal Transduct Target Ther. 2021;6:94. 10.1038/s41392-020-00443-w

56. Yamazaki S, Harata M, Idehara T, Konagaya K, Yokoyama G, Hoshina H, et al. Actin polymerization is activated by terahertz irradiation. Sci Rep. 2018;8:9990. 10.1038/s41598-018-28245-9

57. Sitnikov DS, Pronkin AA, Ilina IV, Revkova VA, Konoplyannikov MA, Kalsin VA, et al. Numerical modelling and experimental verification of thermal effects in living cells exposed to high-power pulses of THz radiation. Sci Rep. 2021;11:17916. 10.1038/s41598-021-96898-0

58. Cherkasova OP, Serdyukov DS, Nemova EF, Ratushnyak AS, Kucheryavenko AS, Dolganova IN, et al. Cellular effects of terahertz waves. J Biomed Opt. 2021;26:090902. 10.1117/1.JBO.26.9.090902

59. Rytik AP, Tuchin VV. Effect of terahertz radiation on cells and cellular structures. Front Optoelectron. 2025;18:2. 10.1007/s12200-024-00146-y

60. Liu X, Qiao Z, Chai Y, Zhu Z, Wu K, Ji W, et al. Nonthermal and reversible control of neuronal signaling and behavior by midinfrared stimulation. Proc Natl Acad Sci U S A. 2021;118:e2015685118. 10.1073/pnas.2015685118

61. Liu X, Wang Z, Qiao Z, Xiao Y, Guo H, Shu Y. Mid-Infrared Light Exhibits Tissue-Specific Transmittance and Modulates Neural Signal Conduction Along Axons. Neurosci Bull. 2026;42:1459–72. 10.1007/s12264-025-01542-w

62. Bo W, Che R, Liu Q, Zhang X, Hou Y, Gong Y. Investigations on Na+, K+-ATPase energy consumption in ion flow of hydrophilic pores by THz unipolar stimulation. iScience. 2023;26:107849. 10.1016/j.isci.2023.107849

