## Supplementary material for "Terahertz waves modulate glial responses and enhance functional recovery after traumatic brain injury in mice": Supplementary Material.docx

Corresponding authors: pihuifeng@tmmu.edu.cn (Huifeng Pi), chunhai_chen@tmmu.edu.cn (Chunhai Chen)

The supplementary material includes Fig. S1 to S4 and Table S1.

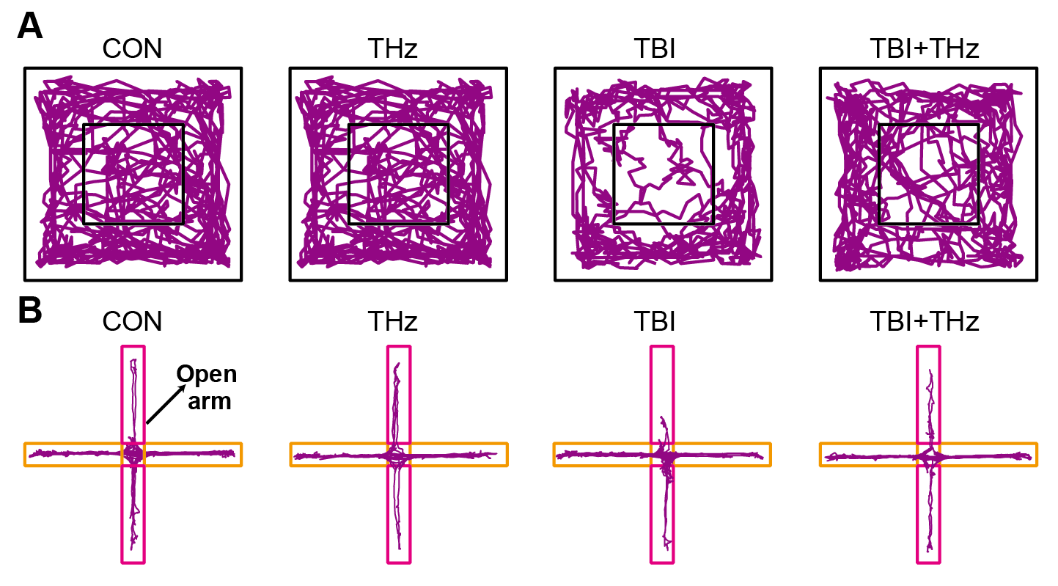

Fig. S1 Representative locomotor traces of the open field test and elevated plus maze tests 7 days after THz wave treatment.

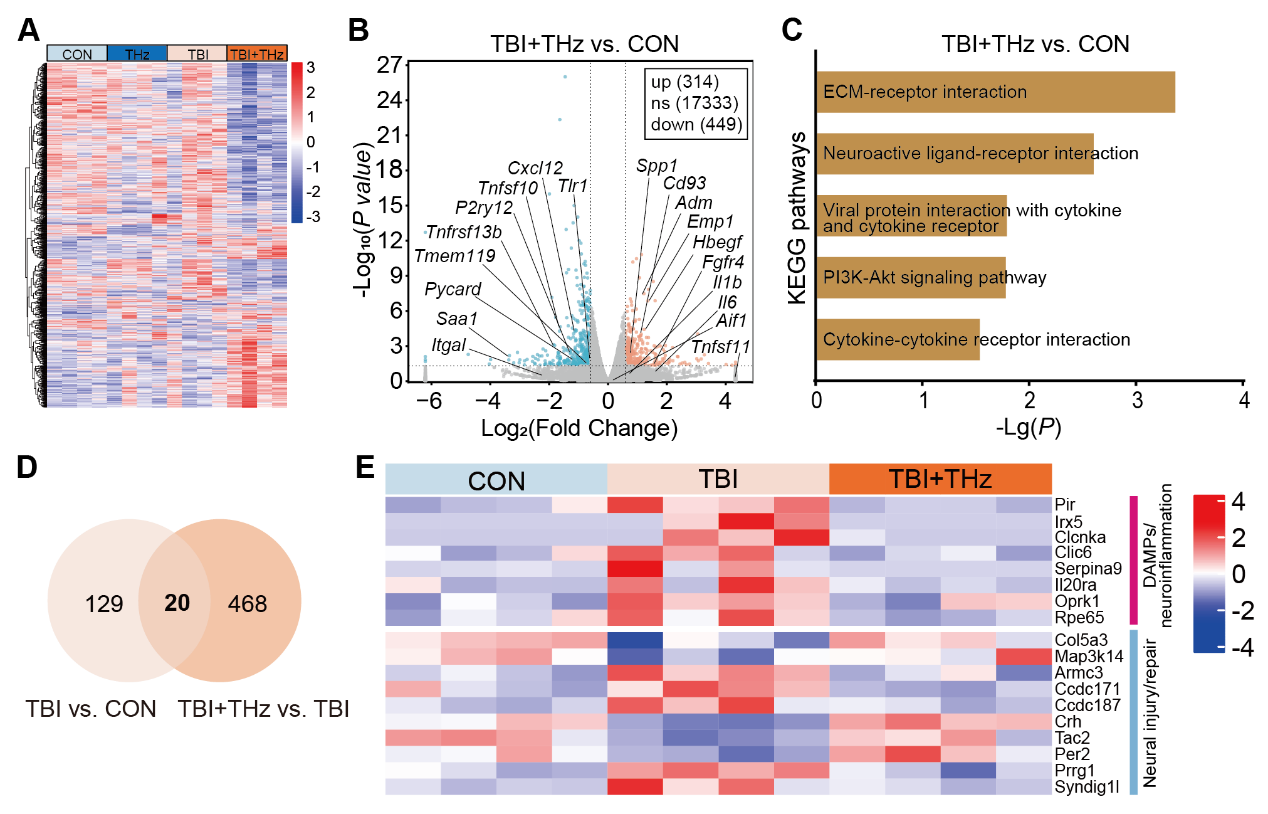

Fig. S2 Global transcriptomic profiling and overlap analysis of TBI mice after THz wave treatment.

(A) Heatmap of the DEGs in all compared groups, including TBI vs. CON, THz vs. CON, TBI+THz vs. TBI, and TBI+THz vs. CON. n = 4 mice in each group.

(B) Volcano plot showing DEGs between TBI+THz group compared to CON.

(C) Bar plot illustrating inflammation-associated terms significantly enriched among the top 10 KEGG pathways.

(D) Venn diagram showing the overlap of DEGs identified in TBI+THz vs. TBI and TBI vs. CON.

(E) Heatmap depicting the expression profiles overlapping genes from (d). The genes are categorized based on their roles in DAMP/inflammation signaling and injury-repair.

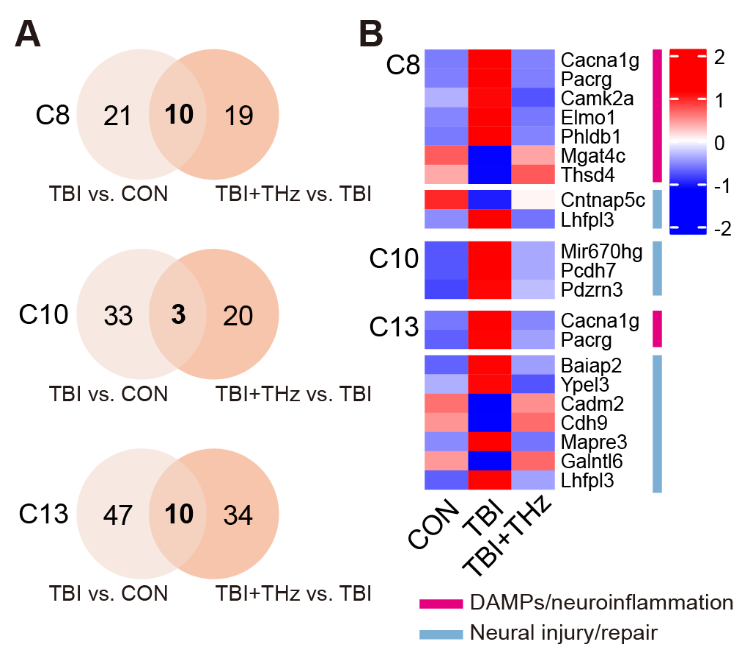

Fig. S3 Transcriptional remodeling of interneurons by THz wave treatment.

(A) Venn diagrams identifying overlapping DEGs between TBI vs. CON and TBI+THz vs. TBI comparisons across interneuron subpopulations (C8, C10, C13).

(B) Heatmap showing the expression profiles of overlapping genes from (a), excluding genes with undefined functions.

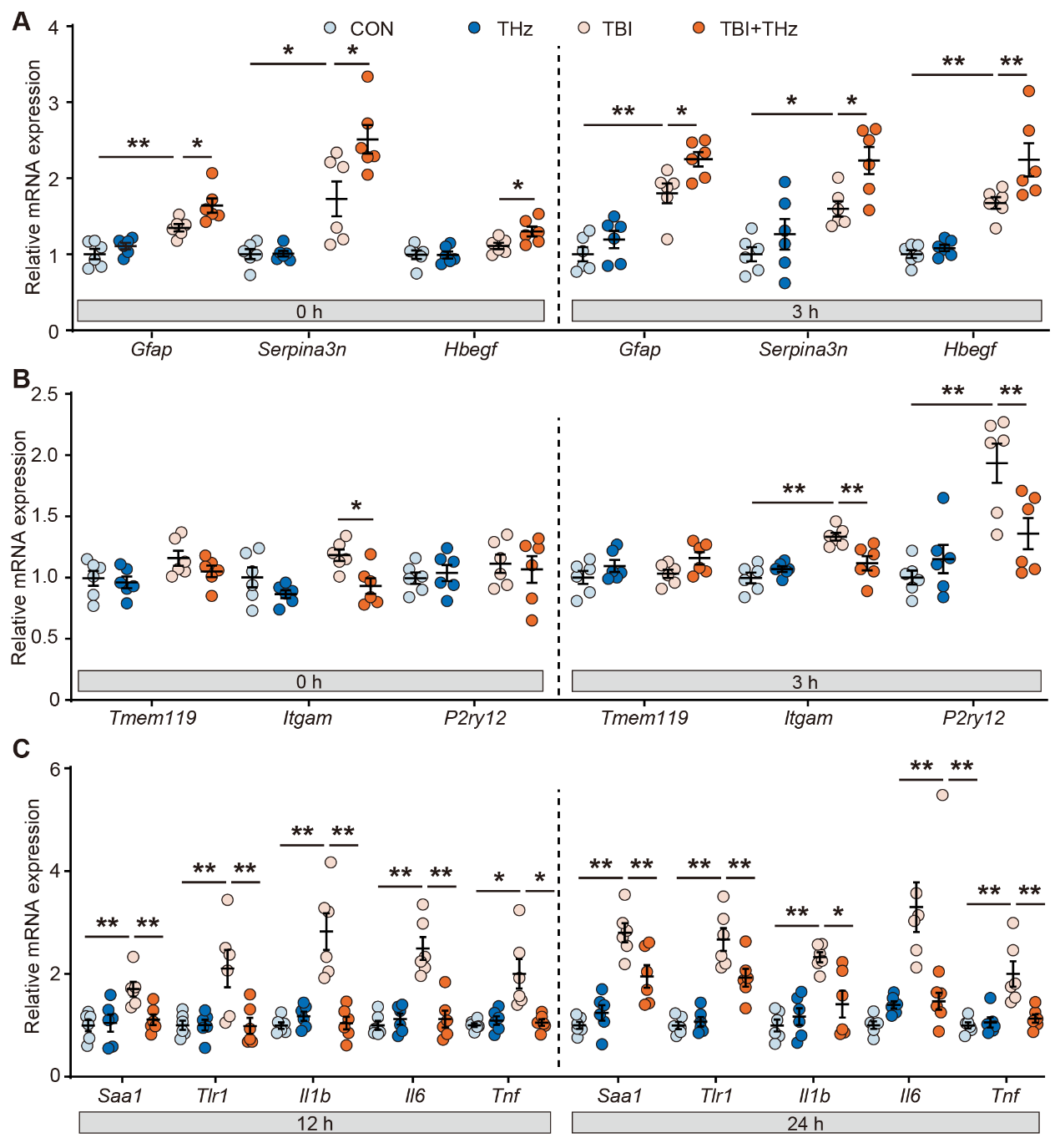

Fig. S4 THz wave treatment modulated gene expression related to glial activation and neuroinflammatory following TBI.

(A, B) Relative mRNA expression levels of reactive astrocyte markers (A) and microglia-specific markers (B) in the peri-lesional cortex at early time points (0 h and 3 h) post-injury.

(C) Relative mRNA expression levels of inflammatory cytokines and acute phase molecules in the peri-lesional cortex 12 h and 24 h post-injury.

n = 6 mice per group. One-way ANOVA with Bonferroni’s post-hoc test was used for most genes. Welch’s ANOVA with Tamhane T2 was used for *Serpina3n* (0 h), *Il1b* (12 h and 24 h), and *Tnf* (12 h). **P*<0.05, ***P*<0.01.

Supplementary Table S1 Primer sequences for real-time PCR analyses.

| Gene | Forward primer | Reverse primer |
| --- | --- | --- |
| *Il1b* | TCCTGTGTAATGAAAGACGGC | ACTCCACTTTGCTCTTGACTTC |
| *Il6* | GATGCTACCAAACTGGATATAATCAG | CTCTGAAGGACTCTGGCTTTG |
| *Tnf* | CTTCTGTCTACTGAACTTCGGG | CAGGCTTGTCACTCGAATTTTG |
| *Tnfsf11* | AGGCTCATGGTTGGATGTG | GAGGACAGAGTGACTTTATGGG |
| *Tnfsf10* | TCTGTGGCTGTGACTTACATG | AAGCAGGGTCTGTTCAAGATC |
| *Tlr1* | GCACAGCTCCTTGGTTTTAATG | CATAGACATTCCTGAGGTCCC |
| *Itgal* | CTATGTAGTGTTGACCTGGACC | CCTGTAGCTCTGAGACCATTTC |
| *Saa1* | CAGGATGAAGCTACTCACCAG | CTTCATGTCAGTGTAGGCTCG |
| *Saa3* | TCAGAAGTTCACGGGACATG | GGGAACAACAGGAAGAGAAAAC |
| *Spp1* | GTGATTTGCTTTTGCCTGTTTG | GAGATTCTGCTTCTGAGATGGG |
| *Gfap* | GAAAACCGCATCACCATTCC | CTTAATGACCTCACCATCCCG |
| *Serpina3n* | TGCAATCACAGGAACCAAGG | CAGTCAGAGGGTACAGTTTCG |
| *Hbegf* | GTCATCGTGGGACTTCTCATG | AGGTTCCTATAGCTCAGGTCC |
| *Tmem119* | CTCCTGAAAGTCCCTGTGC | CGTGGTATCAAGGAGCAGTTAG |
| *Itgam* | CATCCCATGACCTTCCAAGAG | GTGCTGTAGTCACACTGGTAG |
| *P2ry12* | GACACTTTCCCGTATCCAGG | ATCAAGTGCTTCAGGTCGG |
| *Bax* | TTGGAGATGAACTGGACAGC | CAGTTGAAGTTGCCATCAGC |
| *Bcl2* | GGACTTGAAGTGCCATTGGTA | GTTATCATACCCTGTTCTCCCG |
| *Gapdh* | ATACGGCTACAGCAACAGGG | GCCTCTCTTGCTCAGTGTCC |
| *IL1B* | ATGCACCTGTACGATCACTG | ACAAAGGACATGGAGAACACC |
| *IL6* | CCACTCACCTCTTCAGAACG | CATCTTTGGAAGGTTCAGGTTG |
| *TNF* | ACTTTGGAGTGATCGGCC | GCTTGAGGGTTTGCTACAAC |
| *GAPDH* | ACATCGCTCAGACACCATG | TGTAGTTGAGGTCAATGAAGGG |
